# Multiclonal evolution and ongoing genomic instability in multiple myeloma

**DOI:** 10.64898/2026.12.23.776368

**Authors:** Andrew McPherson, Matthew A. Myers, Sarun Sereewattanawoot, Eliyahu Havasov, Kylee Maclachlan, Huiyoung Yun, Nizar Bahlis, Ross Firestone, Alexander Lesokhin, Erin E. Wiedmeier-Nutor, Gareth Morgan, Marta Chesi, Neha Korde, Rafael Fonseca, Leif Bergsagel, Saad Usmani, Sohrab P. Shah, Francesco Maura

**Affiliations:** Computational Oncology, Department of Epidemiology and Biostatistics, Memorial Sloan Kettering Cancer Center, New York, NY, USA; The Halvorsen Center for Computational Oncology, Memorial Sloan Kettering Cancer Center, New York, NY, USA; Myeloma Service, Memorial Sloan Kettering Cancer Center, New York, NY, USA; Mayo Clinic Arizona, Scottsdale, AZ USA; Perlmutter Cancer Center, New York University, New York, NY, USA

## Abstract

Multiple myeloma (MM) develops over decades, yet its evolution remains poorly understood because bulk sequencing obscures clonal dynamics and ongoing genomic instability. We performed single-cell whole-genome sequencing (scWGS) DLP+ on 22 patients and validated in 66 additional patients with single cell copy number data. Phylogenetic reconstruction revealed distinct clones descending from a common post-germinal-center ancestor that, in several patients, diverged early and coexisted for years before diagnosis (multiclonal evolution). Hyperdiploidy and 1q gain can arise as ancestral, subclonal and single-cell events, with convergent acquisition on different parental alleles. A subset of patients showed ongoing genomic instability, defined by three hallmarks: complex structural variants that continued to diversify, with clustered APOBEC mutagenesis; compound copy-number events on already-altered chromosomes; and outlier cells diverging from the ancestral clone. Ongoing genomic instability was associated with early progression. Overall, scWGS DLP+ reveals MM as coexisting lineages shaped by multiclonal competition and ongoing chromosomal instability.

## INTRODUCTION

Multiple myeloma (MM) pathogenesis originates from a B cell that, after undergoing transformation in the germinal center (GC), migrates to the bone marrow and expands as aberrant plasma cell clones, ultimately leading to organ damage.1-3 This complex evolutionary process is characterized by the acquisition and selection of distinct genomic drivers over multiple decades, often following diverse evolutionary trajectories.4-13 Despite treatment advances, MM remains largely incurable; multiple clones frequently survive and drive disease progression, sometimes emerging at different anatomical sites and exhibiting patterns of convergent evolution.14-16 Therefore, understanding the number and nature of these clones, and how they contribute to MM development, clinical presentation, and therapeutic resistance, is essential to fully elucidate MM pathogenesis and develop effective treatment strategies.

Most genomic studies in MM have relied on bulk sequencing approaches, using either single or multiple samples from the same patient, or by comparing patients at different disease stages, ranging from myeloma precursor conditions to newly diagnosed (NDMM) and relapsed/refractory multiple myeloma (RRMM).^4–6,8,10,17–21^ These studies have described distinct temporal patterns of genomic events. Specifically, structural variants (SV) involving *MYC* and mutations in RAS genes are usually late events promoting the progression of precursor conditions into overt MM.^5,8,22^ Genomic complexity, including multiple aneuploidies, focal deletions, alterations of tumor suppressor genes and complex SVs, has been widely reported in MM.^5,19,20,23,24^ However, bulk WGS cannot determine whether these events reflect a single episode of acquisition followed by selection or ongoing genomic instability. Bulk-sequencing-based temporal modeling has recently showed how alterations like hyperdiploidy (HY) and 1q gain, previously assumed to occur at specific stages, can arise and be selected in a more temporally heterogeneous manner.^10,25^ Moreover, models based on mutational signatures have shown that distinct mutagenic processes are active at defined time windows during tumor evolution.^5,6,10,25–28^ For instance, GC-associated single-base substitution (SBS) signatures, such as SBS9, are typically confined to ancestral variants, indicating early activity. In contrast, APOBEC-associated mutagenesis is enriched in subclonal variants, suggesting it plays a role in later phases of tumor evolution.

While informative, these data were generated using approaches limited in resolution, often unable to confidently detect subclonal events below a 10–20% cancer cell fraction (CCF), obscuring cell-level variation, true ancestral genotypes and rare populations. Single-cell RNA sequencing (scRNA-seq) studies have attempted to overcome this limitation by improving resolution;^29–31^ however, the transcriptomic landscape of MM is largely dominated by proliferative and canonical immunoglobulin heavy chain (IGH) translocation signatures, which makes it challenging to resolve small subclonal populations.^21^ Moreover, MM is predominantly driven by copy number alterations (CNAs) and SVs, genomic alterations that are poorly captured by standard scRNA-seq approaches except in larger subclones.^18,19,24,32^

To overcome these limitations, we leveraged single-cell whole-genome sequencing (scWGS) using the Direct Library Preparation Plus (DLP+) platform.^33–36^ This platform achieves high fidelity and high-resolution single cell genomes enabling robust delineation of subclonal genomic architectures across tumor types, often revealing patterns not previously captured by bulk sequencing (**Figure 1A**). We applied this approach to a cohort of 22 patients with MM and myeloma precursor conditions. By integrating single nucleotide variants (SNVs), indels, CNAs, SVs, and mutational signatures, we reconstructed the ancestral and subclonal composition of each patient, uncovering patterns of multiclonal evolution where early divergence of independent tumor clones arising from the same most recent common ancestor (MRCA) compete and evolve over time with divergent genomic profiles. These findings were independently validated in an external single-cell CNA (10x scCNV) dataset of NDMM (n=66).^37^ Interestingly, scWGS DLP+ revealed two distinct genomic patterns: one characterized by a limited number of subclones and relatively stable genomic architecture, and another marked by widespread and ongoing genomic instability, extensive subclonal diversification, and poor response to anti-MM therapies. Overall, these findings reshape our understanding of the genomic life history of MM and provide unprecedented insight into the role of genomic instability in driving subclonal diversification and resistance to our most effective therapies.

**Figure 1:**
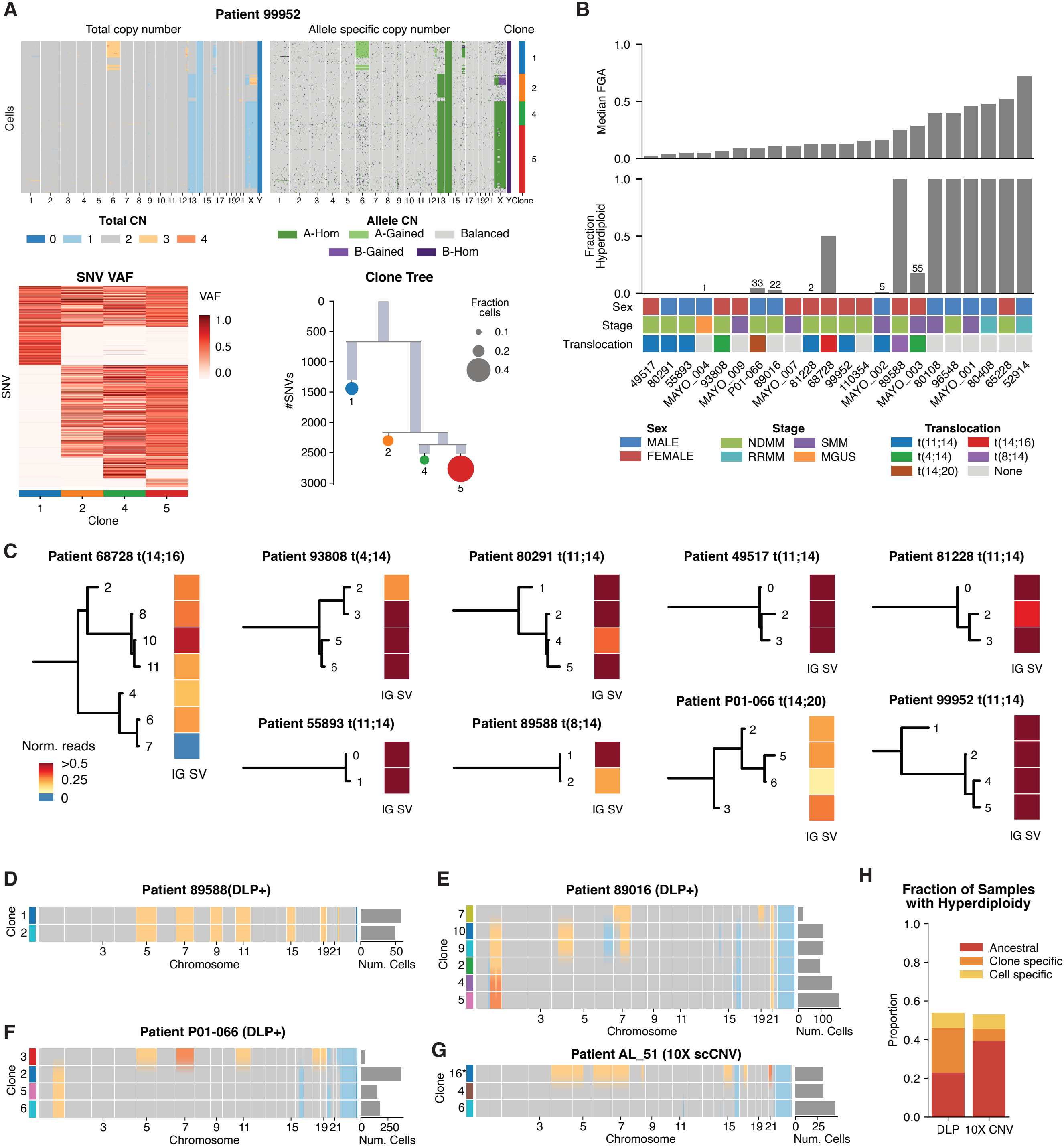
DLP+ of Multiple Myeloma. **A)** Total and allele specific copy number (top), SNV (rows) by clone (columns) VAF heatmap (bottom left) and inferred clone tree (bottom right) for 99952. **B)** Cohort overview with summary statistics for each patient including median FGA across cells (top) and fraction of cells classified as hyperdiploid, excluding WGD cells, (middle), with sex, stage and translocation (bottom). **C)** Clone trees and heatmap showing coverage depth normalized read depth of IG rearrangement structural variation breakpoints for each clone. **D-G)** Total copy number heatmaps of hyperdiploid subclones for patients 89588, 89016, P01-066, and 10x single cell copy number aberrations (scCNA) cohort patient AL-51. The asterisk in G reflect the HY clone. **H)** Fraction of patients with ancestral, clone-specific and cell-specific hyperdiploidy in the DLP and 10x scCNA validation cohort.

## RESULTS

### Multiple myeloma single cell WGS profile

We applied scWGS DLP+ to CD138+ plasma cells from bone marrow of 22 patients with MM and myeloma precursor conditions (**Figure 1B; Supplementary Tables 1-2**).^38^ Our cohort included 1 patient with monoclonal gammopathy of undetermined significance (MGUS), 6 patients with smoldering multiple myeloma (SMM), 13 patients with NDMM, and two RRMM. DLP+ sequencing yielded a median of 342 cells per patient with a median coverage of 0.08× per cell (**Supplementary Figures 1A-C**). Aneuploidy, measured by median fraction of genome altered (FGA), varied across the cohort, primarily driven by HY (**Figure 1B**). For each patient, we inferred somatic SNVs, SVs and haplotype-specific copy number (HSCN; allele-specific copy number phased to parental haplotypes across cells) relative to a matched normal sample or, where none was available, a pseudobulk of diploid cells from the DLP+ data (**Supplementary Table 1**, **Methods**), as previously described.^33,34^ Haplotype-specific resolution additionally enabled detection of copy-neutral loss of heterozygosity (CN-LOH) and determination of whether cells sharing a given chromosomal gain or loss had affected the same or distinct parental haplotypes. To understand patterns of evolution, we reconstructed clonal composition integrating SNVs with haplotype-specific copy number by building an initial clone tree using Phertilizer^39^ followed by clone refinement using haplotype-specific copy number profiles and reassignment of SNVs to branches using a probabilistic model (**Methods**). Finally, we estimated per-branch mutational-signature contributions with mmsig.^40^ This analysis allowed us to reconstruct phylogenetic trees with ancestral and subclonal events. Events detected in 10 or less cells were defined as cell-specific (**Methods; Supplementary Figure 2**).

Bulk WGS from matched aliquots of cells was available for 13 out of 22 patients (**Supplementary Table 3**), enabling assessment of mutation calling accuracy in DLP+ with respect to bulk WGS.^41,42^ Considering the total mutational burden, DLP+ recovered approximately 60% of all mutations (**Supplementary Figure 3A**), with lower detection rates observed in samples with fewer cells and lower sequencing coverage (80108, 89588, 55893, and 110354; **Supplementary Figure 1C, Supplementary Figure 3A-B**). Focusing on MM defining genomic events, we evaluated the 91 known driver genes affected by somatic mutations and 88 loci recurrently affected by CNA (**Supplementary Figure 3C**).^19^ Overall, DLP+ SNV and indel uninformed calling detected 49% of mutations in driver genes and 100% of recurrent CNA (**Supplementary Figure 3C-D**). As expected, the samples with lowest number of cells sequenced showed the lowest concordance (e.g., 110354 and 80108). Evaluating SV calling accuracy, DLP+ recovered IGH translocations for all 9 patients for which these events were identified by bulk WGS and clinical FISH (**Supplementary Table 1; Figure 1C**).

scWGS DLP+ revealed how key recurrent events were distributed across cells and clones. IGH translocations, when present, were detected in all clones, consistent with their initiating role in MM pathogenesis (**Figure 1C**). The only exception was patient 68728, in which t(14;16)(*IGH*;*MAF*) was detected in 6 of 7 clones; the six positive clones span multiple branches, consistent with early acquisition, and the one negative clone had relatively low coverage. HY showed a markedly different pattern: while 7 of the tumors harbored large ancestral HY populations (**Figure 1D**), an additional 4 tumors exhibited small HY subclones (**Figure 1E-F**), and 3 exhibited 1-5 HY cells (**Supplementary Figure 4A**). For example, in NDMM patient 89016, gain of chromosome 21 was the only change shared by all clones (**Figure 1E**). A minor HY clone (22 cells; 0.03 CCF) carried additional gains of chromosomes 7 and 19 but lacked the 1q gain and 16q loss present in the other clones, indicating that HY arose on a separate branch that diverged early, after gain of chromosome 21. In a second NDMM patient, P01-066, the genomic profile was characterized by a dominant clone with 1q gain and 16q loss, and a smaller one with HY gains of 5, 11 and 19, and two additional copies of chromosome 7 (33 HY cells; 0.05 CCF; **Figure 1F**). Interrogating 66 NDMM patients with available 10x scCNV,^37^ we confirmed the existence of clone-specific HY in 4/66 patients (**Figure 1G-H**) and cell-specific HY in an additional 5/66 patients (**Supplementary Figure 4B)**. Whole-genome doubling (WGD) was detected in individual cells in 4 NDMM patients and more extensively in P01-066, where 36 cells (4.9%) were WGD. These were distinct from the HY subclone: halved, their profiles matched the non-HY clones. Cell-specific WGD was also observed in both RRMM patients. In the scCNV validation cohort, cell-specific and subclonal WGD were detected in 11 and 1 NDMM patients, respectively.^9,33^

Overall, these findings provide direct single-cell evidence for the late and stepwise acquisition of HY previously inferred from bulk WGS molecular timing and longitudinal FISH,^10^ and show that HY and WGD sub-populations frequently exist at CCF below the resolution of bulk sequencing.

### Early divergence of myeloma subclones in MM

Clonal heterogeneity is a known feature of MM, historically regarded as a hallmark of late progression that arises as SMM advances to symptomatic MM or at relapse.^43,44^ The SNV-resolved phylogenies inferred from scWGS DLP+ let us test this directly, revealing unexpectedly diverse architectures with both early and late divergences evident in the varying length of truncal branches (**Figure 2A-C**; **Supplementary Figure 5**). Among the NDMM cases, 5 patients exhibited phylogenetic trees with late divergence in which over 90% of age-associated SNVs originated before the MRCA, with relatively small subclonal branches (for example patient 96548, **Figure 2C-E**). This evolutionary pattern is consistent with previous bulk WGS and whole exome sequencing studies and supports the historical model in which most clonal heterogeneity emerges relatively late, during progression from SMM to symptomatic MM.^6,12,13,27,45^ Note that fewer than 200 cells were captured for three of these patients, potentially limiting our ability to capture potential divergent populations. In contrast, 4 NDMM patients (68728, 89016, 99952 and P01-066) displayed an early divergence pattern, in which the MRCA contained less than 50% of age-associated SNVs while at least two subclones with distinct CNA profiles coexisted at diagnosis (**Figure 2C**). Patient 68728, for example, was an NDMM case with t(14;16)(*IGH*;*MAF*) whose sample at time of diagnosis contained an almost equal mixture of two major clones, one characterized by loss of 13 and the other by a HY genotype with gains of chromosomes 3, 7, and 19 (**Figure 2F-G**). An additional smaller clone was also detected, with cells harboring a unique gain of 9q and 16q loss. Interestingly, both HY and del(13q) were noted in the FISH clinical report. Importantly, the GC-associated mutational signature SBS9 was predominantly detected in the ancestral clone (i.e. trunk of the phylogenic tree), indicating that all clones originated from the same post-GC B cell harboring t(14;16)(*IGH*;*MAF*) before undergoing independent evolutionary trajectories. In another patient, P01-066, the HY subclone diverged from the remaining clones after only about 600 age-associated SNVs versus the average of 1,370 total for each clone (**Figure 2H**; see also **Figure 1F**). Patient 99952 also exhibited an early divergence with 350 mutations occurring prior to divergence and an average of 1,260 total for each clone (**Figure 2I**). These findings indicate that multiple genomically distinct malignant populations had diverged from the same MRCA and coexisted in the bone marrow long before diagnosis.

**Figure 2:**
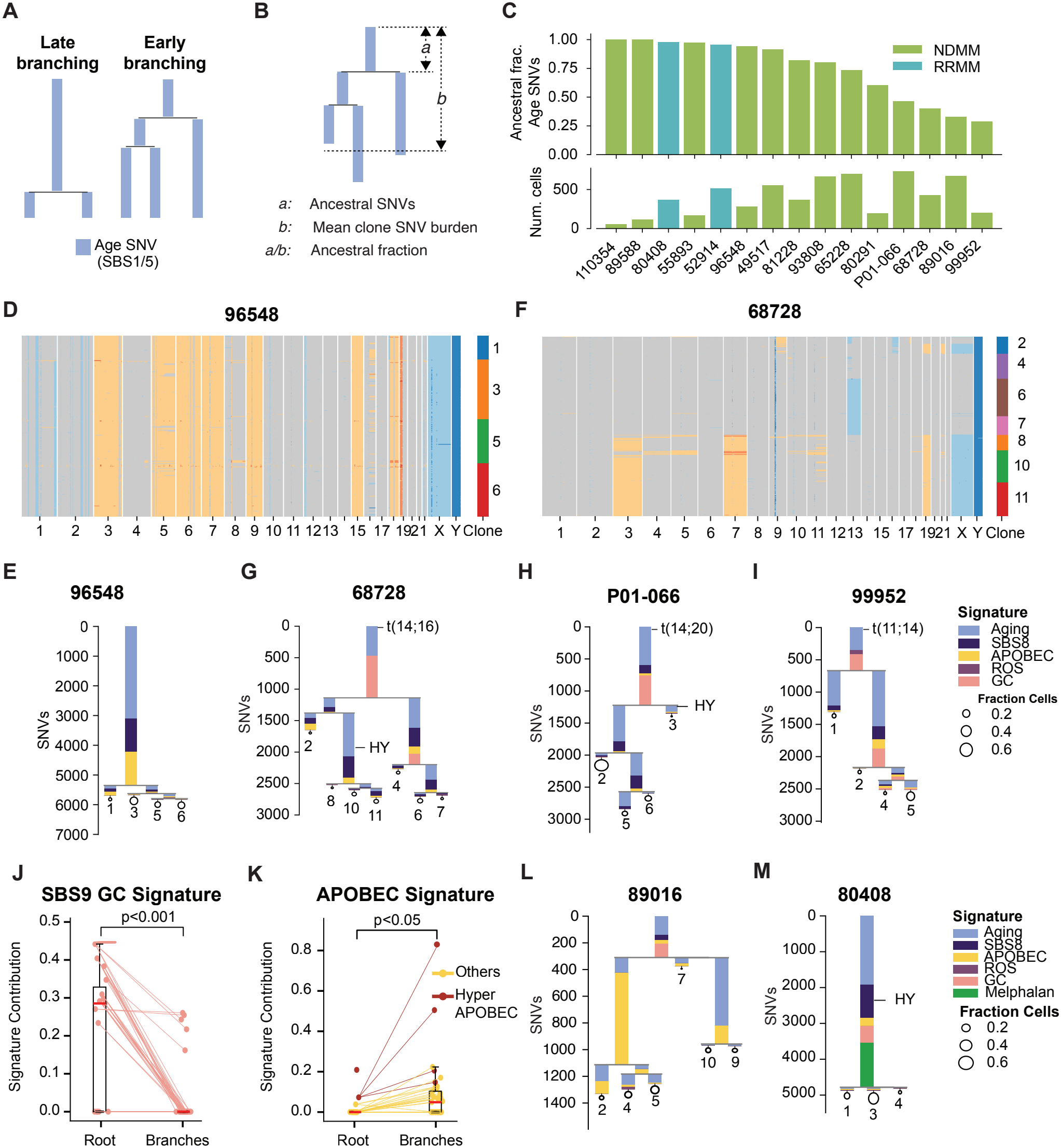
Timing clonal divergence and germinal center mutational activity. A-B) Diagram depicting early vs late divergence. C) Fraction of each clones age-associated mutations that occurred prior to the MRCA of all clones, averaged across clones for each patient (top). Number of malignant cells sequenced for each patient (bottom). Bars are colored by the clinical state of each patient’s sample. **D)** Total copy number heatmap for 96548. **E)** Clone tree for 96548. **F)** Total copy number heatmap for 68728. **G-I)** Clone trees for 68728, P01-066 and 99952 respectively, displayed as for D. **J)** Germinal center signature contribution for truncal vs branch specific SNVs. **K)** APOBEC signature contribution (SBS2+SBS13) for truncal vs branch specific SNVs colored by hyper-APOBEC classification. Hyper-APOBEC: >10% contribution of APOBEC-associated mutations to the total mutational burden.^19^ **L-M)** Clone trees for 89016 and 80408 respectively, displayed as for E. In E, G-I and L-M Each branch of the clone tree is colored by the fraction of SNVs inferred to arise from each signature. In (E) 96548, the lack of SBS9 in the trunk is explained by the predominance of APOBEC activity, which accounts for the contribution of other signatures, as previously described.

For NDMM and RRMM, SBS9 was found in the trunk for all patients in which SBS9 was detected, including for the 4 patients with early divergence (**Figure 2J**). SBS9 was rarely detected in the branches, however in 3 NDMM patients we found evidence of prolonged GC mutational activity with SBS9 mutagenesis in the early branches (**Figure 2G**, **Figure 2I** and **Supplementary Figure 5**).^5,10,11,46^ While SBS9 was enriched or exclusively detected in the MRCA, APOBEC mutagenesis displayed the opposite temporal pattern and was largely confined to the later branches of the phylogenetic trees (**Figure 2K**). Surprisingly, although APOBEC activity has traditionally been considered a late event,^28,47^ we detected APOBEC-associated mutations in early branches immediately following the initial divergence from the MRCA (patients 99952, 89016, 68728). These findings suggest that APOBEC mutagenesis might begin shortly after malignant transformation, following GC exit, rather than exclusively during advanced disease. Notably, APOBEC activity was not uniformly distributed across branches. Instead, distinct evolutionary trajectories accumulated markedly different APOBEC burdens, consistent with episodic or burst-like APOBEC activity. For example, patient 89016, a MM lacking a canonical IGH translocation, exhibited early divergent evolution in which one major clone accumulated extensive APOBEC mutagenesis while the parallel clone showed substantially lower APOBEC activity (**Figure 2L**). These observations are consistent with previous reports identifying APOBEC as a marker of malignant transformation in MGUS and SMM^8^ and support experimental evidence that APOBEC activity occurs intermittently in mutational bursts rather than continuously.^48^

The two RRMM patients also showed long truncal MRCA with few branch-specific mutations (**Supplementary Figure 5**). In 80408, whose sample was collected at relapse after high dose melphalan and autologous stem cell transplantation, a substantial fraction of truncal SNVs were attributed to the melphalan-associated signature SBS99/SBS-MM1 (**Figure 2M**),^11,49,50^ indicating that the MRCA of the sampled cells arose after melphalan exposure. The long trunk in this patient therefore reflects a therapy-induced bottleneck rather than late divergence during disease progression.

Overall, these data suggest that evolution in MM is not a process of successive complete clonal expansions in which each fitter clone entirely supplants its predecessor. Rather, the disease progression, in a substantial fraction of cases, follows a more complex branched evolutionary trajectory, with multiple subclones coexisting and expanding within the same tumor microenvironment over decades.

### Copy number drivers are repeatedly acquired throughout MM evolution

Recurrent CNA such as gain of chromosome 1q and loss of chromosome 13 and 16q are enriched at progression and relapse in MM and 1q has been associated with poor outcomes.^5,17–20,51,52^ Bulk sequencing studies have largely modeled these alterations as single events that are acquired and then selected,^9^ although high-risk alterations can already be present in small subclones at diagnosis.^37^ It remains unclear how prevalent these alterations are in the smallest cell populations, whether cells carrying the same alteration acquired it independently, and when during tumor evolution the processes generating them are active. To assess this, we computed ancestral, clone-specific (i.e. subclonal) and cell-specific CNAs for each NDMM patient within our cohort (**Figure 3A**, **Supplementary Figure 2**, **Methods**). For event rate analysis, we excluded cells with highly distinct CNA profiles including cell-specific WGD and cells with large numbers of losses and gains characteristic of crisis during cell division (0-5 cells per patient, i.e., outlier cells; **Figure 3B**).

**Figure 3:**
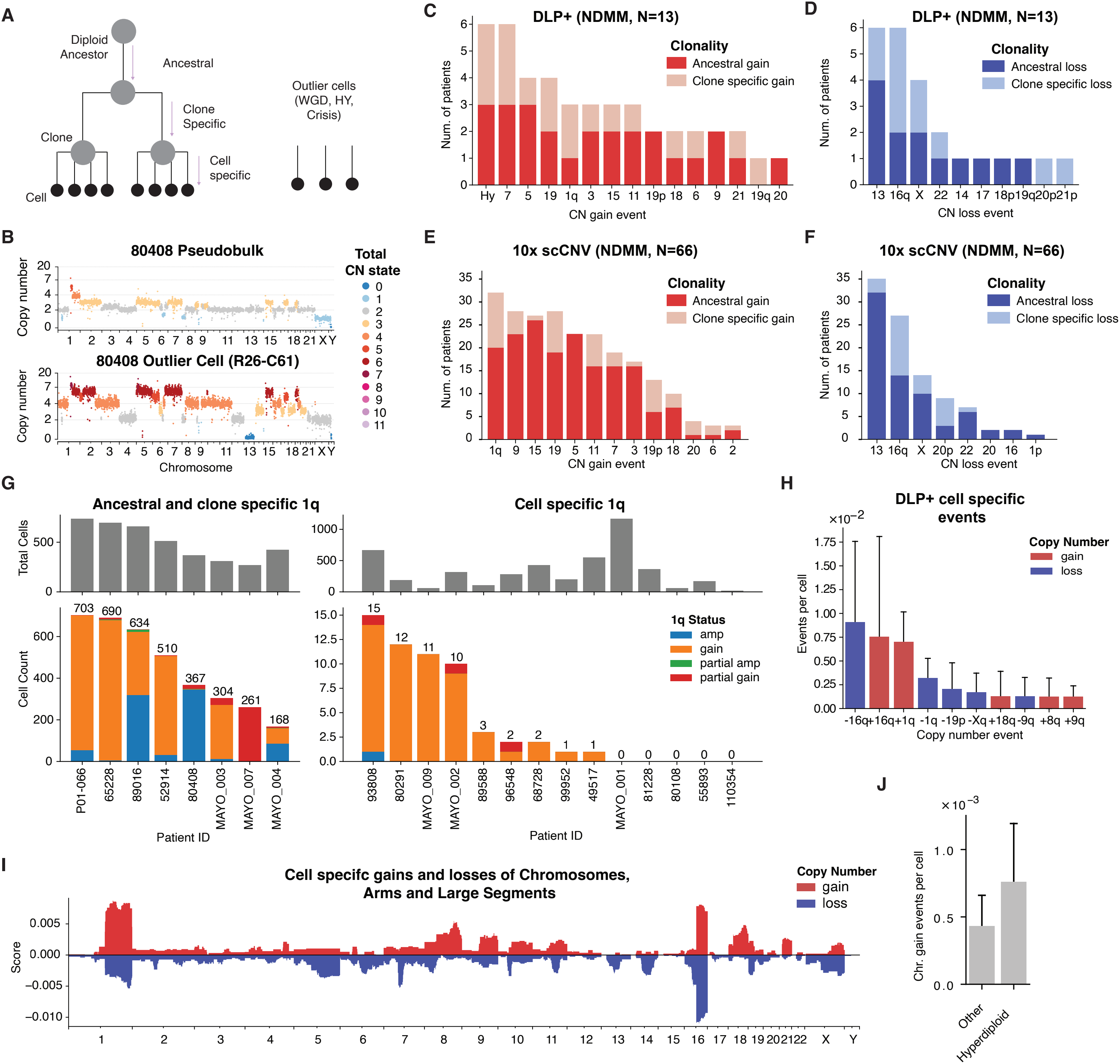
Patterns of evolution at single cell resolution. **A)** Diagram defining ancestral, clone-specific and cell-specific copy number changes. **B)** Copy number profile of an outlier cell from patient 80408 (bottom) and the pseudobulk for the same patient (top). **C)** Number of patients with an ancestral or clone-specific copy number gain event showing the top 15 events by total count. **D)** Number of patients with ancestral or clone-specific copy number loss events showing the top 10 events by total count. **E)** Number of patients from the 10x scCNV cohort with an ancestral or clone-specific copy number gain event showing the top 15 events by total count. **F)** Number of patients from the 10x scCNV cohort with ancestral or clone-specific copy number loss events showing the top 10 events by total count. **G)** Counts of cells with full or partial gain (3 copies) or amplification (>3 copies) of 1q split by whether the patient has clone-specific or isolated 1q events (clone level if more than 90% of the cells of at least one clone have the gain, otherwise isolated). **H)** Rates of cell-specific copy number events for the most frequent events, ranked by mean rate across patients. Bars show the mean number of events per cell across patients; error bars show 95% confidence intervals. **I)** Genome wide profile of copy number gains and losses including chromosome, arm and large segment (>= 15Mb) events. **J)** Average rates (events per cell) of whole chromosome gains for hyperdiploid versus non-hyperdiploid chromosomes.

Ancestral and clone-specific events recapitulated the known MM CNA landscape: gains favored the odd-numbered chromosomes of HY, and 1q gain, chromosome 13 loss, and 16q loss were each observed both ancestrally and in subclones (**Figure 3C-D**), a pattern replicated in 66 NDMM patients profiled with 10x scCNV (**Figure 3E-F**). At the clone level, extending the analysis to the whole series, 1q gain was detected in 8 of 22 patients (4 ancestral, including one with gain of a large 1q segment, and 4 clone-specific; **Figure 3C**). Given its association with survival,^52^ we investigated 1q gain in smaller populations and found an additional 9 patients with cell-specific 1q gain, thus only 5 of the 22 patients lacked cells with 1q gain (**Figure 3G**). In the external scCNV cohort (n=66), we observed clonal (≥95% of cells), subclonal (5–95%) and low-prevalence (<5%) 1q gain in 18, 11, 27 cases of NDMM, respectively, for a total of 85% of patients with at least 1 cell with 1q gain (**Supplementary Figure 6**). In our cohort, cell-specific gains and losses also included 16q loss, 16q gain and 1q gain as the three most frequently observed events (**Figure 3H-I**) indicating that these alterations arise more often than other arm-level changes, are better tolerated, or both. Gains of HY chromosomes were only marginally favored over other chromosomes at a single cell level (**Figure 3J**), suggesting that chromosomal gains occur at similar rates for HY and non-HY chromosomes. Overall, these data showed how common CNA events and putative drivers could be observed in both subclones and single cells across our cohort.

### Single cell WGS evolution in myeloma precursor conditions

To determine whether these evolutionary patterns were already present in precursor disease, we analyzed six SMM cases and one MGUS case. Similar to MM, all SMM cases showed subclonal heterogeneity with distinct subclones detected by CNA and/or SNV (**Figure 4A-D and Supplementary Figure 5**). For SMM patient MAYO_003, we sequenced bone marrow (BM) samples obtained from three serial archival timepoints (diagnosis, 5 years, and 8 years at progression to MM), allowing reconstruction of clonal evolution over time from precursor to MM progression. Phertilizer identified four major clones with shared GC mutations (**Figure 4E-F**). Clone 1 was hyperdiploid, with gains of chromosomes 3, 7, 9, 11, 12, 17 and 19, whereas clones 4 and 5 were non-hyperdiploid, gaining 1q and chromosomes 3 and 17 and losing chromosome 13, and clone 2 was an ancestor of clones 4 and 5 with allelic heterogeneity of 1q and chromosome 13 (**Figure 4E, Supplementary Figure 7A**). Haplotype-specific copy number revealed mirrored allelic imbalance at both shared gains:^53^ clone 1 gained one parental haplotype of 1q and chromosome 3, and clones 4 and 5 the other, consistent with independent acquisition in the two lineages. HY clone 1, diploid for chromosome 13, fell from 73% of cells at diagnosis (19/26) to 27% at 5 years (17/63) and 8% at progression (17/223). Non-HY cells rose correspondingly, but through clonal succession: clone 2 accounted for all of them at diagnosis and 5 years, and clones 4 and 5 for all of them at progression (206/223, 92%) (**Figure 4G**). Considering only 1q gain and 13 loss, 27 of 312 cells (9%) matched neither the HY clone state nor the predominant non-HY state. These cells were concentrated in the precursor samples (7/26, 27% at diagnosis; 15/63, 24% at 5 years) and rare at progression (5/223, 2%). They included 3 cells at 5 years that had lost the alternative chromosome 13 haplotype (**Figure 4G, Supplementary Figure 7B**). Several non-clonal states recurred across independent timepoints; 1q gain without 13 loss, for example, was present at all three. Together, these many small populations, down to single cells, suggest ongoing chromosomal instability in precursor disease, generating a diverse reservoir of 1q/13 variants from which the progressing clone was selected.

**Figure 4:**
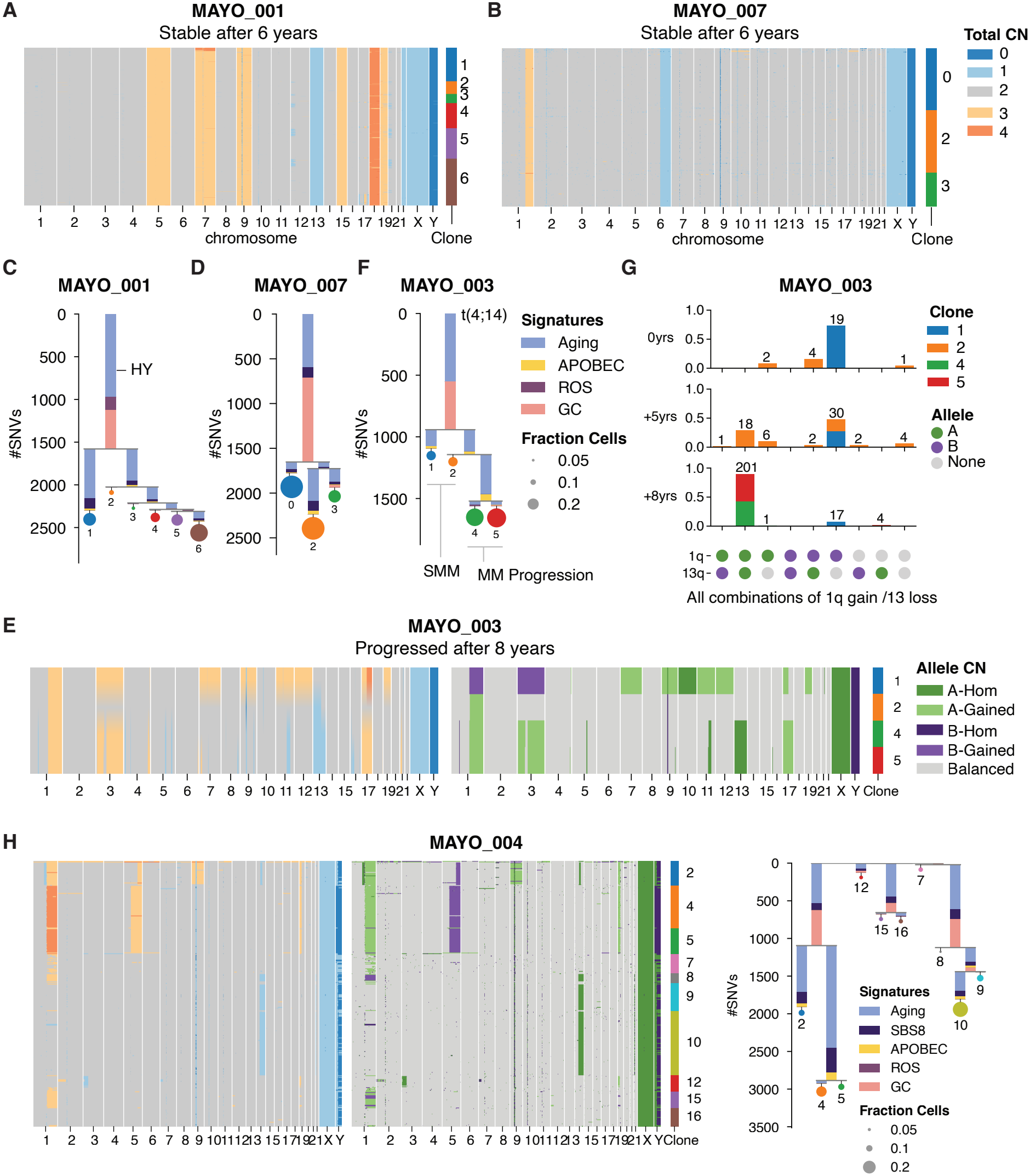
Copy number evolution in Myeloma Precursors. A-B) Total copy number heatmaps for MAYO_001 and MAYO_007. **C-D)** Clone trees for MAYO_001 and MAYO_007. Each branch of the clone tree is colored by the fraction of SNVs inferred to arise from each signature. **E)** Total (left) and allele specific (right) copy number heatmap for clones from patient MAYO_003. **F)** Clone tree for MAYO_003, displayed as for C. **G)** Fraction of cells (y axis) with 1q gain and 13 loss for each combination of alleles (x axis) within each sampled timepoint for patient MAYO_003. Bars are colored by clone, denoting the fraction of cells from that clone with the specific combination of alleles. Numbers at the top of each bar denote the total number of cells with the given allele states. **H)** Total copy number heatmap (left) and SNV clone tree (right) for MAYO_004. Each branch of the clone tree is colored by the fraction of SNVs inferred to arise from each signature.

The earliest clonal divergence was evident in the patient MAYO_004, from whom we sequenced a single MGUS sample with three distinct immunofixation bands (**Figure 4H**). MAYO_004 was predicted to harbor 3 large clones and one small clone. The truncal branch of the inferred tree was very short, and the majority of GC associated mutations were restricted to clone-specific branches indicating these subclones represent separate tumors originating independently from distinct B-cells. To test this hypothesis, we obtained clonoseq results for this patient, then performed targeted alignment of single cell sequencing reads to the IG sequences identified by clonoseq (**Methods**). The increased coverage depth for this tumor allowed assignment of IGH and immunoglobulin lambda (IGL) sequences to a clone with 14q and 22p loss, and a different IGH sequence to a clone with 1q amplification, 5q gain and 19p gain, supporting distinct B-cell origins for at least two of these clones.

Overall, these data indicate that patterns of early clonal divergence are also present in myeloma precursor conditions and may significantly drive progression to active disease. Furthermore, beyond these early-divergent lineages, we found evidence that some patients harbor independent aberrant plasma cell clones arising from distinct MRCAs, each shaped by a separate GC reaction. These extreme examples illustrate how competitive and complex the clonal evolutionary landscape of MM and its precursor conditions can be.

### Haplotype-specific genomic heterogeneity in recurrent multiple myeloma copy number changes

Next, we leveraged haplotype-specific copy number calls to identify instances of mirrored allelic imbalance^53^ within each patient. Mirrored allelic imbalance arises when the same genomic region is independently altered on different parental homologs in distinct subpopulations of cells and thus provides direct evidence that the same CNA event occurred more than once (**Figure 5A**). For chromosomes and chromosome arms, within the same patient we identified instances of a loss (or gain) event in one population of cells and a loss (or gain) of the other allele in a distinct population of cells. The most frequent events were 1q gain (11 patients), 16q loss (9), and loss of chromosome 13 (6) when ranked by the number of patients with at least one instance of mirrored allelic imbalance (**Figure 5B**). Mirrored allelic imbalance was evident between clones, as in MAYO_003 described above and in 89016, where one subclone carried 1q gain and 16q loss affecting different alleles from those in the four non-HY clones (**Figure 5C**). Isolated cells or small cell populations also exhibited mirrored allelic imbalance. For example, in patient 80291, most cells retained a single copy of both parental alleles of 1q and 16q; however, a small subset of cells showed 1q gain, with the A allele gained in some cells and the B allele gained in others (**Figure 5D**). Loss of 16q was also present, with B-allele loss in 12 cells and A-allele loss in one cell. Considering both 1q and 16q, we observed 8 different combinations of allele states (**Figure 5D**). The diversity of allele-state combinations suggests that 1q gain and 16q loss are frequent recurrent events in this patient. Cells were more likely to be affected by changes on both 1q and 16q (as opposed to one without the other) than expected by chance (p-value = 2.6e-11, Fisher’s exact test), consistent with a subset of cells more prone to chromosomal instability. Finally, mirrored allelic imbalance of 1q also occurred on a background of ancestral and clone-specific 1q gain in 7 of the 8 such patients. For instance, patient 52914, who had RRMM and a long truncal branch consistent with extensive therapy-induced selection (**Figure 5E**), carried a clonal gain of the 1q A allele, timed at approximately 60% of the way along the truncal branch in mutation time (i.e., molecular time; **Figure 5F**). Nevertheless, we identified small subpopulations and individual cells with alternative 1q allele states, including gain of the B allele despite the background of ancestral A-allele gain (**Figure 5E,G**). Allelic heterogeneity at 1q in 52914 thus persisted after clonal selection of the A-allele gain, consistent with allelic heterogeneity and chromosomal instability persisting beyond the selection and expansion of the 1q gain population.

**Figure 5:**
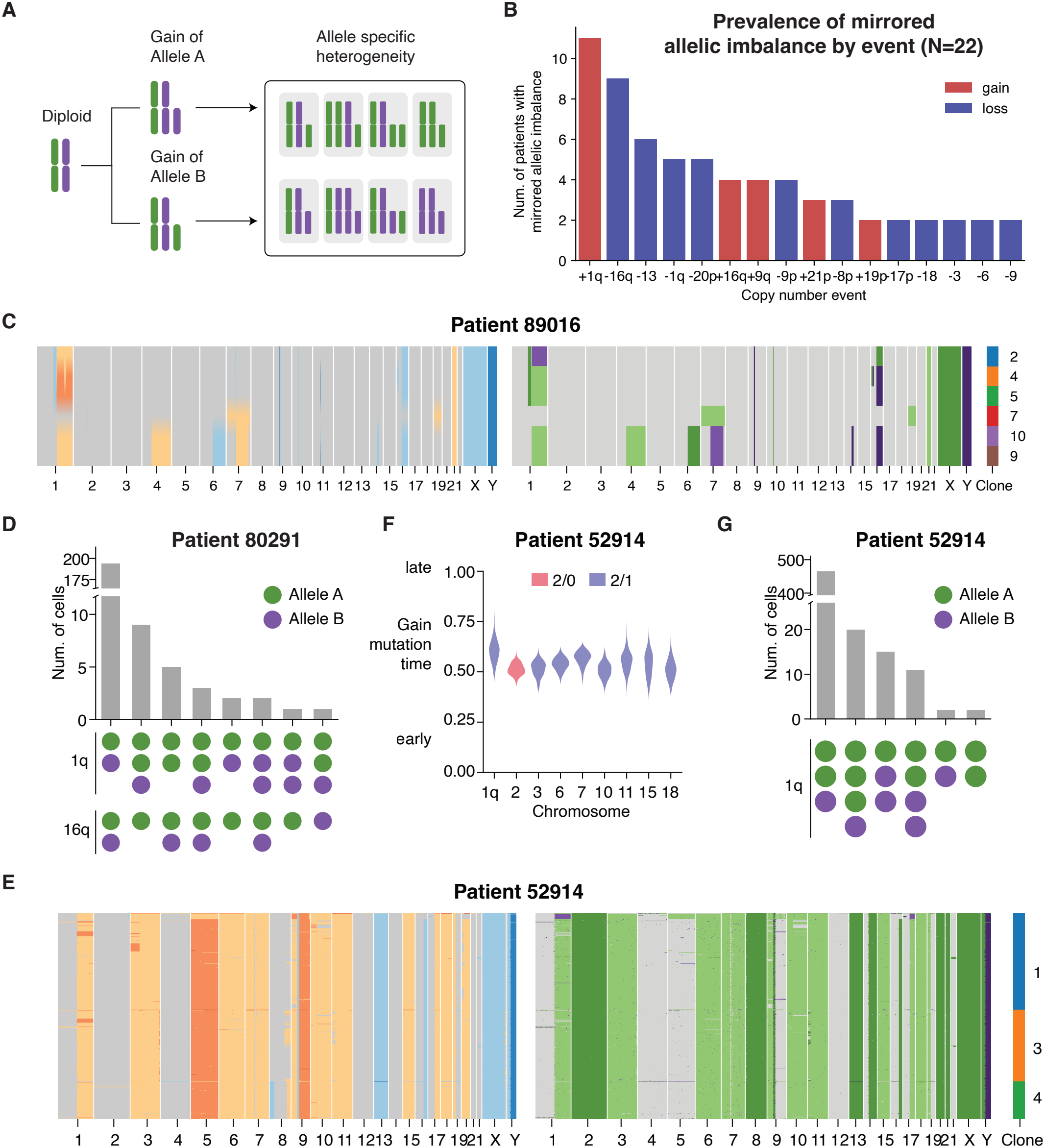
Allele specific heterogeneity and convergent evolution. **A)** Diagram of mirrored allelic imbalance. **B)** Counts of patients in whom the same copy number change affects one parental allele in one cell subset and the other parental allele in a distinct cell subset. **C)** Total and allele specific copy number (left) and SNV Clone tree (right) for patient 89016. **D)** Counts of cells for each combination of allele specific copy number of 1q and 16q for patient 80291. **E)** Total and allele specific copy number (left) and SNV Clone tree (right) for patient 52914. **F)** Posterior estimates of mutation timing for arm and chromosome gains in 52914. **G)** Counts of cells for each combination of allele specific copy number of 1q for patient 52914.

Together, these results indicate that the CNA enriched in MM clones are not rare, isolated events but arise repeatedly through an ongoing process. This process remains active after clonal expansion: in patients with near-clonal 1q gain, subsets of cells had acquired additional or alternative 1q allele states, involving alternative parental alleles.

### Complex SVs can continue to evolve after clonal acquisition

Genomic instability can give rise to chromothripsis and other complex SVs, which are well-recognized features of MM genomes. These events have generally been regarded as stable, as their structure rarely changes across longitudinal bulk WGS studies. We leveraged our scWGS DLP+ data to determine whether chromothripsis and complex SVs are fixed early in evolution, as has been suggested by bulk sequencing studies,^9,20,23^ or whether the processes generating these changes are dynamic and ongoing. If complex SVs are fixed early, they should be shared with uniform structure across all malignant cells; conversely, subclonal copy number states or clone-specific breakpoints would support ongoing evolution of complex rearranged structures. In line with prior criteria,^20^ we defined a complex SV as a cluster of three or more SVs in which each SV has at least one breakend within 100 kb of a breakend of another SV in the cluster (**Supplementary Figure 8A**, see **Methods**). In addition, we classified each complex SV as unstable if the CNA differed across clones for any of the breakpoints (see **Methods**), indicating that the rearranged locus was not conserved in a uniform state across the sequenced population. We identified 44 complex SVs across 7 NDMM and RRMM patients in our cohort, 38 (86%) of which had a consistent CNA and SV profile across all cells and were therefore classified as stable. For example, the chromosome 6 complex SV in patient 96548 had homogeneous CNA and the same breakpoints across all four clones (**Figure 6A-B**). In contrast, 6 complex SVs showed evidence of instability (3 in 93808, 2 in 96548, 1 in 89016, **Supplementary Figure 8B**). For example, patient 93808 harbored chromothripsis that was detected by both bulk (**Figure 6C**) and scWGS DLP+. However, among events that appeared stable and clonal in bulk WGS, three complex SVs were unstable at the single-cell level, involving chromosomes 13 and 17. A further complex SV on 16p was confined to clone 3, with a focal gain visible at 50 kb resolution but below the resolution of the 500 kb stability analysis. Because the events on chromosomes 13, 16 and 17 varied extensively between cells, we used this patient as a high-resolution case study of unstable complex-SV architecture. Every cell carried evidence of a chromosome 17 amplification coincident with the complex SV breakpoints, indicating that the SV originated in the MRCA. Re-clustering the cells from this patient at 50 kb resolution (see **Methods**) identified 42 subclusters with distinct CNA profiles across chromosomes 16 and 17 (**Figure 6D**). To measure how much of this heterogeneity lay within each of the larger, primarily SNV-based Phertilizer clones, we computed the Shannon entropy of each clone’s subcluster proportions. Entropy is zero when all of a clone’s cells share one subcluster and increases with the number and evenness of subclusters (**Figure 6E**). Entropy was highest in clone 6, in which chromosome 16 remained intact, so its heterogeneity arose from chromosome 17 alone. In clones 3 and 5, chromosome 16 showed serration-type CNA changes:^54^ telomere-bound deletions whose endpoints differed from cell to cell, and a few cells in clone 3 had lost the chromosome entirely. All cells in clone 2 shared a single chromosome 16 configuration, a small 16p deletion with focal amplification of *TNFRSF17* (BCMA), yet chromosome 17 was again heterogeneous at the complex-SV locus. Because the cells of each SNV-defined clone share an MRCA, this within-clone heterogeneity indicates that the chromosome 17 amplicon continued to diversify after the initial rearrangement, rather than arising in a single burst followed by stability.

**Figure 6:**
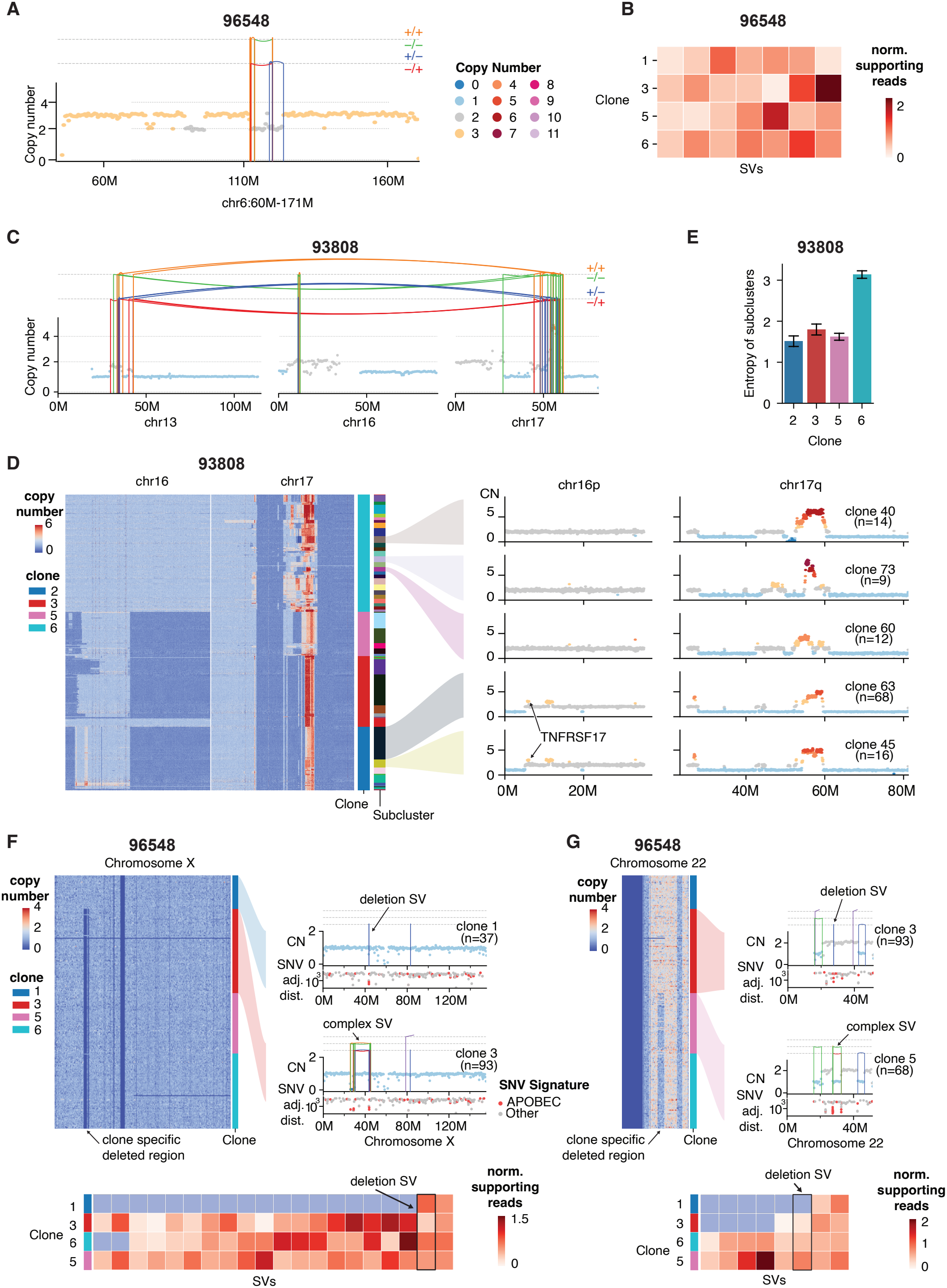
Ongoing chromothripsis and complex SV. **A)** Pseudobulk SV breakpoints and copy number for a complex SV on chromosome 6 in patient 96548 **B)** Normalized supporting read count for SV breakpoints shown in A. **C)** Pseudobulk SV breakpoints and copy number for chromothripsis and complex SV in patient 93808 involving chromosomes 13, 16 and 17. **D)** Heatmap (left) and example clone profiles (right) showing copy number heterogeneity on 16 and 17 for the numerous subclusters generated by ongoing chromothripsis in patient 93808. **E)** Heterogeneity of each Phertilizer cluster (x-axis) with respect to subclusters measured by shannon entropy of subcluster proportions within each clone (y-axis). **F)** Raw copy number heatmap for chromosome X (top left) with copy number profiles of two clones shown in detail (top right) including SNVs and SVs, for patient 96548. SNVs are plotted with the y-axis denoting the distance to the closest adjacent SNV, colored by APOBEC classification. Also shown is the matrix of SV by clone breakpoint prevalence as measured by the read count normalized by coverage depth (bottom). **G)** Chromosome 22 in patient 96548 shown as for F.

Thanks to the ability of scWGS DLP+ to call SNVs, we characterized the presence of clustered APOBEC mutations near breakpoints, which are known to associate with complex SVs in MM. However, association does not necessarily imply acquisition at the same time (**Supplementary Figure 8**). Using the DLP+-derived phylogeny, we showed that adjacent SNVs and SVs shared clonality more often than random pairs (permutation test, 10,000 permutations, p=1e-4; **Supplementary Figure 8G**), indicating that these events were acquired together during evolution rather than merely co-localizing in genomic space. Importantly, these clustered APOBEC mutations further confirm ongoing genomic instability following distinct complex events. For example, complex SVs on chromosomes X and 22 in patient 96548 and chromosome 17 in 93808 showed smaller deletions shared across clones preceding larger rearrangements confined to descendant clones (**Figure 6D–G**), each with adjacent clustered APOBEC SNVs, supporting stepwise acquisition of structural complexity on already rearranged chromosomes (**Supplementary Figure 8**). Overall, this pattern was not observed for other complex SVs, indicating that only a fraction of complex SVs retain a degree of instability over time, thereby promoting ongoing subclonal diversification and emerging as a clear hallmark of genomic instability in MM.

### Genomic instability in multiple myeloma

The preceding analyses show that CNA and SV alterations continue to arise throughout MM evolution. Because chromosomal instability is both a mechanism for generating such alterations and a phenotype in its own right, associated with higher-risk disease in other tumor types,^55^ we next investigated whether additional features, beyond unstable complex SVs, reflect ongoing genomic instability. For this analysis, we included all NDMM samples except 110354, in which the limited number of cells precluded a comprehensive assessment of these features. Overall, we identified two additional hallmarks of genomic instability in MM. The first hallmark of genomic instability was the presence of outlier cells: individual tumor cells whose copy-number profiles diverged markedly from either the ancestral or the late clone from the same patient (**Figure 3B** and **7A**; see **Methods**). Outlier cells were detected in 7 of 14 patients (50%), typically at low frequency (1–5 cells per patient), consistent with recent, private acquisition rather than clonal expansion (**Figure 7B**). In patient 65228, for example, the pseudobulk profile showed a relatively simple pattern of odd-chromosome gains and a few losses, whereas five outlier cells, three of which are shown in **Figure 7A**, each carried a distinct set of additional aberrations. These included cells with further whole-chromosome and arm-level gains (R16-C52), cells with additional losses across multiple chromosomes (R32-C19), and one cell with a near-tetraploid, highly rearranged genome with widespread high-level gains, consistent with WGD followed by further copy-number changes (R25-C42). Because these profiles were not shared with any other cell, they most likely represent recent, ongoing chromosomal missegregation events, many of which may be unfit and fail to expand. Together, outlier cells provide a direct single-cell readout of ongoing chromosomal instability that cannot be captured by bulk sequencing.

**Figure 7:**
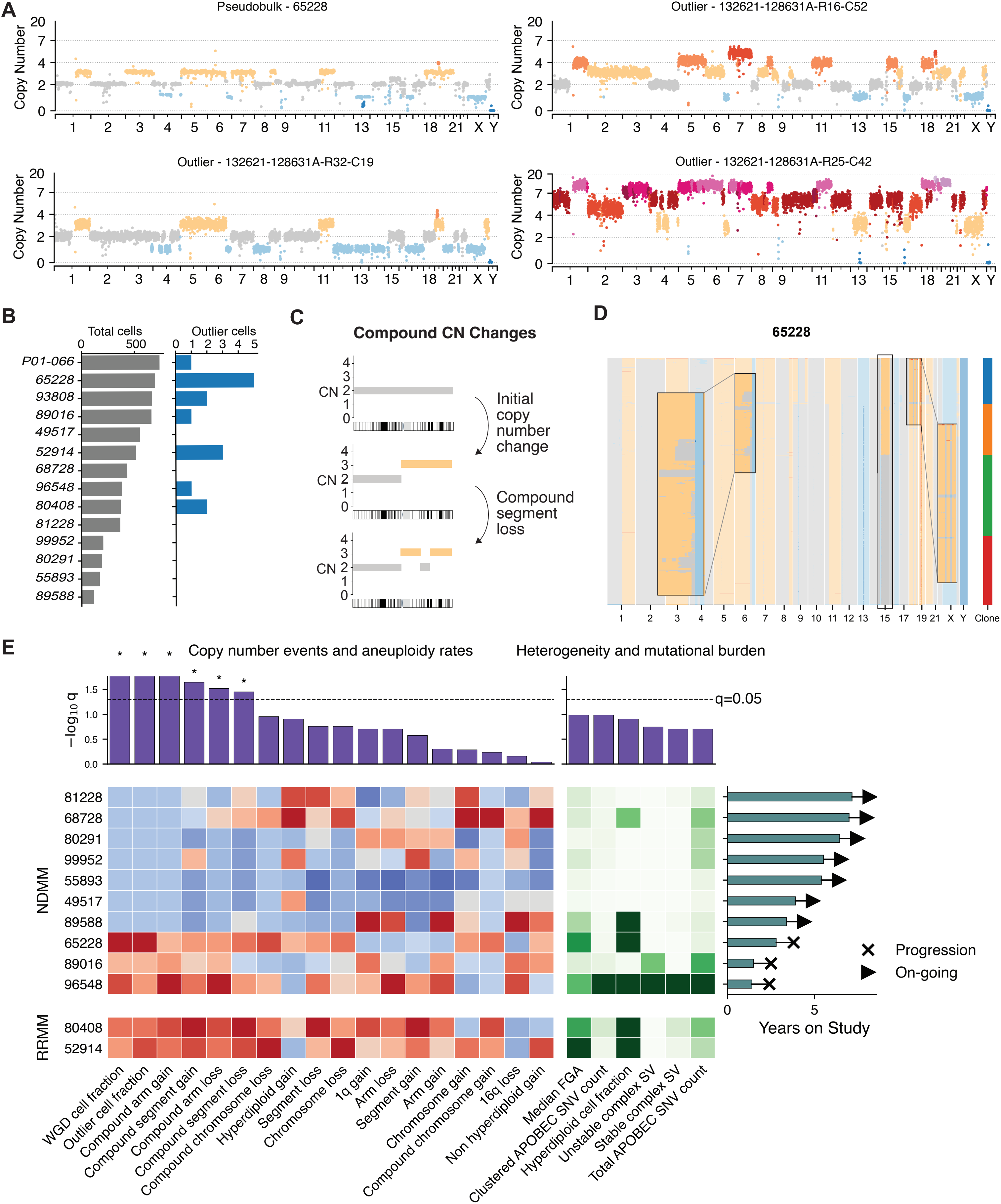
Hallmarks of genomic instability in multiple myeloma. **A)** Genome-wide copy-number profiles from patient 65228: the pseudobulk profile (top left) and three representative outlier cells (R16-C52, R32-C19 and R25-C42), whose copy-number profiles diverge markedly from every clone identified in the same tumor. Each dot is a genomic bin, colored by inferred copy-number state (blue, loss; gray, neutral; yellow to red, increasing gain). **B)** Number of high-quality cells sequenced (left) and number of outlier cells detected (right) per patient. **C)** Schematic of a compound copy-number event: an initial copy-number change (here, a gain of a chromosome arm) is followed by a second, independent change (here, a segmental loss) within the already-altered region. **D)** Single-cell copy-number heatmap for patient 65228. Rows are individual cells grouped by clone (right color bar), and columns are genomic positions ordered by chromosome. Insets highlight compound events, in which secondary copy-number changes are superimposed on previously gained chromosomes in a subset of cells. **E)** Chromosomal instability features for 10 NDMM and 2 RRMM and association with progression. The left heatmap shows cell or small clone copy number and aneuploidy rates with colors encoding percentiles for each feature. The right heatmap shows additional heterogeneity and mutational burden features with colors encoding the raw value scaled to the max for that feature across patients. The top barplot shows BH adjusted q values for each feature, comparing values between the 7 non-progressed NDMM patients and the 3 progressed NDMM plus the 2 RRMM patients. The barplot on the right shows time to progression or last follow-up for NDMM patients. All patients were treated with immunomodulatory agents, proteasome inhibitors, and dexamethasone, with or without anti-CD38 monoclonal antibodies. Sample 110354 was excluded because the low number of cells did not allow for a reliable investigation of these distinct genomic features.

The second comprises CNAs acquired on an already-altered chromosome, which we term compound events (**Figure 7C**). For example, deletion of one copy of a gained chromosome returns total copy number to two, either with or without CN-LOH. scWGS DLP+ data are particularly well suited to identifying compound events, since the sequenced population can potentially capture cells that harbor the first event but have not acquired the second; placing these cells on the SNV phylogeny reveals the order in which the events occurred.^33^ Ancestral and clone-specific compound events were present in 8 of 15 NDMM and RRMM patients, involved arms or segments in 7 (**Supplementary Figure 9**), and were also frequent in small populations and individual cells. In patient 65228, for example, chromosome 6 showed serration-type CNAs, chromosome 18 a segmental deletion and chromosome 15 a whole-chromosome loss, each arising on an ancestral 2/1 gain of the same chromosome (**Figure 7D**).^32^

We then investigated the relationship between the three hallmarks of genomic instability in MM and outcome using progression-free survival data available for 10 patients with NDMM treated with immunomodulatory agents, proteasome inhibitors, and dexamethasone, with or without anti-CD38 monoclonal antibodies (**Supplementary Table 1**).^41,42^ Three of these patients progressed within the first 34 months, whereas none of the remaining seven progressed during follow-up (median, 5.5 years; range, 3.4–7.2 years). Among the three patients who progressed, one never achieved minimal residual disease (MRD) negativity, while the other two initially achieved MRD negativity but subsequently progressed. We compared these 7 non-progressing patients with the 3 progressing patients together with the 2 RRMM patients. Features included rates of cell-specific gains and losses of chromosomes, arms, and segments (with 1q and 16q considered separately, and chromosome gains divided into hyperdiploid and non-hyperdiploid), the compound version of each event type, the fractions of outlier and WGD cells, and mutational burden measures including APOBEC SNV count, complex SV count and FGA. Cell-specific event counts and outlier and WGD cell counts were compared with regression models that account for the number of cells analyzed per patient, with significance assessed by exact permutation of outcome labels. The remaining patient-level features were compared with Mann–Whitney U tests, and all p-values were corrected together by Benjamini–Hochberg (**Methods; Figure 7E**). Six features were significantly associated with progression: compound arm gain and loss, compound segment gain and loss, and outlier and WGD cell fractions. The same distinction was evident at the level of ancestral and clone-specific events: compound arm or segment events were present in all 3 progressing NDMM patients and both RRMM patients, but in none of the 7 non-progressing NDMM patients (**Supplementary Figure 9B**). WGD cells were likewise restricted to the progressing and RRMM patients (5/5), as were unstable complex SVs (2/5), whereas cell-specific 1q gain and 16q loss were present in both groups.

## DISCUSSION

Over the last 60 years, our understanding of MM pathogenesis has progressively expanded, from the discovery of myeloma precursor conditions that always precede MM, to the canonical initiating events such as IGH translocations and HY, to finally a more comprehensive transcriptomic and genomic profiling of the disease with the identification of hundreds of genomic drivers. ^8,19,21,56–61^ MM evolution has often been modelled as a series of clonal sweeps, in which progressively fitter clones replace their predecessors and ultimately progress to MM.^4,12,13,45^ Under this model, subclonal diversity at diagnosis must have arisen recently. This view has been progressively revised: serial sampling revealed competing subclones with alternating dominance,^62^ and studies leveraging spatial heterogeneity and multiple biopsies have shown that heterogeneity and distal seeding can arise earlier than previously thought, sometimes years before diagnosis.^43,44,63^ In parallel, molecular timing models showed that genomic alterations, including HY, can be acquired during different time windows, likely reflecting different waves of selection.^10^ However, these models relied on bulk sequencing, which cannot resolve the intermediate states of compound events, such as cells carrying a gain but not the subsequent overlapping loss, nor more generally the persistent divergent populations that retain earlier evolutionary states and would reveal the order of events. Single-cell approaches have begun to address this. CNA inference from scRNA-seq, including haplotype-aware methods applied to MM,^64^ is limited by sparse data and expression noise to large alterations in large clones. Single-cell CNA profiling of MM has described the prevalence of key alterations, but without a systematic treatment of CNA evolution.^16,37^ This study is the first in which scWGS DLP+ was applied to MM and precursor conditions. Our results challenge the model of successive clonal sweeps and its implication that subclonal diversity arises late: in a fraction of MM, clones descended from the same post-GC cell diverged early and coexisted, likely for decades, before diagnosis. Such prolonged coexistence implies that selection among lineages was not strong or uniform enough to produce complete sweeps, whether because fitness differences were small or because spatial segregation across marrow sites slowed replacement. Sometimes, as in MAYO_003, one clone achieved dominance only after a long period of coexistence and competition with other clones; in other cases, the two clones coexist until diagnosis, sometimes in almost equal proportions. Residual populations stemming from the ancestral clone are also detectable, suggesting the existence of multiple clones persisting after this divergent evolutionary path. The only exception was seen in the MGUS patient (MAYO_004), where the different clones originated from unrelated post-GC B cells. While this is a single case, it shows how complex and multi-clonal the path from germinal center to clonal plasma cell dyscrasia can be. Despite the observed early divergence, lineages within the same patient were found to have repeatedly acquired the same alterations. Mirrored allelic imbalance showed that 1q gain arose independently more than once in 11 of 22 patients, including in distinct clones of the same tumor, and at least one cell carried 1q gain in 77–85% of patients across our cohort and the 10x validation cohort.^37^ Similarly, HY, often considered a canonical initiating event, was acquired late in several patients and in subclones below the resolution of bulk WGS, consistent with molecular timing estimates.^10^ Together, these findings indicate that MM evolves as multiple coexisting lineages (i.e. multiclonal evolution) that independently acquire the same drivers, so that a driver present in nearly all tumor cells need not reflect a single event or a single selective sweep, as in MAYO_003, where every clone carried 1q gain but on different parental haplotypes.

Although MM genomes are often complex, complexity does not imply instability. A single complex event such as chromothripsis can be acquired early, stabilize in the genome and be shared identically by all tumor cells of the subsequent expansion, without ongoing genomic instability. Such a tumor is complex but not unstable. In contrast, a complex event that continues to propagate without stabilizing, generating multiple divergent clones and outlier cells, reflects genuine instability. The extent of ongoing genomic instability in MM has been debated^65^: serial samples often retain most of their CNA profile,^4,6,21^ and chromothripsis and other complex SVs appear stable in bulk WGS.^65^ Our analysis provides direct evidence of genomic instability in a fraction of MM, capturing three distinct hallmarks: unstable complex SVs, outlier cells and compound events. All three are recognizable mainly at the level of individual cells or small clones, and are therefore largely undetectable by bulk WGS.^66^ While this constitutes direct evidence of genomic instability in MM, larger cohorts are needed to quantify the prevalence and clinical impact of genomically unstable disease. Notably, despite the limited size of our cohort, we observed a preliminary but significant association between features of genomically unstable tumors and resistance to anti-MM therapies. This would confirm and extend recent findings linking genomic complexity to increased clinical aggressiveness and poor outcomes with the most effective therapies currently available for MM.^23,42,67^

Overall, this study revealed the feasibility and unique resolution of scWGS DLP+ in MM and precursor conditions, expanding our understanding of MM pathogenesis and evolution. As distinct genomic patterns such as genomic complexity and instability have been linked to SMM progression, high proliferation, and loss of plasma cell identity with subsequent resistance to plasma cell-based therapies,^8,67^ future studies with scWGS DLP+ resolution will be able to quantify this instability and its relationship with plasma cell identity escape, potentially providing robust biomarkers for high-risk MM.

## ACKNOWLEDGMENTS.

This work was supported by the Myeloma Solution Funds (MSF), The Paula and Rodger Riney Foundation, Memorial Sloan Kettering Cancer Center National Cancer Institute (NCI) Core Grant (P30 CA 008748) and NIH-NCI (R37CA289752)

FM is supported by NIH-NCI (R37CA289752), Myeloma Solution Funds, Comedy vs Cancer, Cycle for Survival, and by the Paula and Rodger Riney Foundation.

A.M. is supported by International Myeloma Society and NIH-NCI (R37CA289752).

K.M. has received funding from the Multiple Myeloma Research Foundation, the American Society of Hematology, and the International Myeloma Society.

S.Z.U is supported by the MMRF, Blood Cancer United, the International Myeloma Society and the NIH-NCI.

## AUTHOR CONTRIBUTIONS STATEMENT

F.M. and A.M. designed and supervised the study, collected, generated, and analyzed the data, and wrote the paper. S.Sh. supervised the study, generated the data and wrote the paper. S.Z.U. supervised the study, collected the samples and wrote the paper. L.B., R.F., N.K., M.C., G.M., E.W.N., A.L., R.Fo., collected the samples. N.B. shared genomic data. H.Y. supervised and performed the DLP+ sequencing. K.M. supervised the sample collection and bulk WGS generation. E.H., S.S., and M.A.M. performed genomic analysis.

## SUPPLEMENTARY TABLES

**Supp. Table 1**: Patient cohort with patient sex, stage, progression-free survival status and time in years for the 10 NDMM patients in the outcome analysis, IG translocation by FISH, treatment received, and whether the patient had matched normal WGS or whether diploid DLP cells were used as the matched normal.

**Supp. Table 2**: DLP sample inventory with counts of cells that pass each stage of filtering and the relative collection time of each sample in months. Columns: n_cells_total, cells sequenced, excluding control wells; n_cells_high_quality, cells with a quality score above 0.75; n_cells_filtered, high-quality cells that passed the normal-cell, S-phase and noisy-ploidy filters (Supp. Table 4); n_cells_analysed, filtered cells left after removing the hand-curated problematic cells; coverage_filtered, summed coverage depth of the filtered cells.

**Supp. Table 3**: Tumor WGS inventory with each WGS dataset annotated as whether it was derived from the same aliquot as for DLP.

**Supp. Table 4**: Patient- and sample-specific thresholds used for DLP cell filtering (normal-cell, S-phase, and noisy-ploidy filters). Cells were kept if state_var, median_changepoint_prevalence and longest_135_segment (in bp) were above the listed value, and n_brk and state_rt_spearman below it. Entries are missing if no such filter was applied.

## METHODS

### Sample collection and sequencing

All samples were collected in accordance with the Declaration of Helsinki under tissue collection protocols approved by the Institutional Review Board of Memorial Sloan Kettering Cancer Center. Written informed consent was obtained from all patients. Bone marrow CD138+ plasma cells were sorted for both bulk and single cell sequencing for all patients. Matched normal samples were sequenced for 20 of 22 patients. For the remaining two patients (49517 and 110354), a pseudobulk normal was constructed by pooling DLP+ cells classified as normal (diploid, without CNA; see *Copy number calling and cell filtering*)

### Bulk WGS data analysis

13 patients included in the study have available and previously published bulk WGS.^41,42^. WGS data were processed with the Isabl platform.^68^ Single-nucleotide variants (SNVs) were called with Mutect2, Strelka2 and CaVEMan, and small insertions and deletions (indels) with Strelka2, Mutect2 and Pindel. SV were called with GRIDSS, BRASS, DELLY and IgCaller, and CNA were inferred with Battenberg and ASCAT.^42^

### scWGS DLP+ data analysis

#### Copy number calling and cell filtering

Single-cell DNA sequencing data was analyzed using the Mondrian pipeline (https://github.com/mondrian-scwgs/mondrian), and alignment, GC correction using modal quantile regression, total copy number calling using HMMCopy,^34^ and haplotype-specific copy number calling using signals^54^ were performed as previously described.^33^ Cells with a quality score above 0.75 were kept and control wells were removed. The remaining cells were filtered in three steps: (i) normal cells, identified by low copy-number state variance; (ii) S-phase cells, identified by a high breakpoint count, low median breakpoint prevalence or high correlation with replication timing; and (iii) cells with no segment at copy-number state 1, 3 or 5 longer than a minimum length, which are typically mis-scaled high-ploidy profiles. Thresholds were chosen for each library by inspecting cells ranked by each feature and are given in **Supplementary Table 4**; a filter with no threshold was not applied to that library. A set of problematic cells not removed by the above filtering were curated by hand. Each cell’s total and allele-specific profiles were viewed beside the patient pseudobulk, and 35 cells in 11 patients were flagged. The removed cells included cells without LOH in a sample with near universal LOH of specific chromosome (likely tumor normal doublets), highly segmented profiles, and cells with few differences from an integer multiple of a normal profile.

#### Pseudobulk normal

For two patients in our cohort, 49517 and 110354, we were unable to obtain a matched normal for WGS sequencing. For these two patients, we instead created a pseudobulk of diploid cells and used the resulting BAM file in place of a normal WGS reference. Normal (diploid) cells were identified from HMMcopy integer copy number states using identify_normal_cells in mondrian_utils. Control wells and cells classified as S-phase were excluded, along with cells with fewer than 500,000 reads or a quality score below 0.85. For each remaining cell, the copy number state vector was restricted to the genomic bins present in a reference normal CNA profile. An aneuploidy score was then computed as the Hamming distance between the cell’s state vector and the reference profile, which is the fraction of bins whose integer state differs from the reference. Cells with an aneuploidy score ≤ 0.005 were classified as normal, meaning at most 0.5% of bins deviated from the reference (roughly 15 Mb at 500 kb bin resolution).

#### SNV calling and filtering

SNVs were called from the DLP+ pseudo-bulk samples using Mutect2.^69^ For each patient, the union set of calls across samples was considered. Filter-passing SNVs from Mutect2 were then filtered using ArtiCull to remove likely artifacts from DLP+ sequencing.^70^ SNVs were further restricted to those with at least 4 alternate reads, and either TLOD score at least 10 or VAF at least 0.1. We also ran mutationseq^71^ and excluded from analysis any SNVs that were flagged as having indels in supporting reads (in all samples for the patient, where applicable).

#### Identifying SNV clones

We used Phertilizer ^39^ to identify SNV-based clones from DLP+ sequencing data. For these analyses, we ignored any SNVs in regions where at least 5% of cells had LOH or at least 10% of cells had a different copy number state from the most abundant state. Phertilizer was run with default parameters with the exception of the number of restarts, which was increased to 100, and the command-line (overall) random seed which was fixed at 0 for reproducibility. After running Phertilizer and before downstream processing, we automatically identified up to 1 normal clone for each patient (as the clone whose SNV cluster density was less than half of the maximum among all clones for all SNV clusters) – we then removed this clone from the tree (and reassigned the descendant subtree to its parent, where relevant). For patients P01-066 and 68728, we manually corrected the placement of small clones with unique copy number profiles.

#### Reassigning cells to SNV clones

In DLP+ data, due to low (typically <0.2X) coverage, copy number signal is much richer than SNV signal: in individual cells, copy number profiles (which rely on hundreds to thousands of reads per bin) are much more reliable than detection of specific SNVs (as alternate reads may be absent due to lack of coverage). Thus, despite the fact that methods like Phertilizer are designed for single-cell DNA-seq data, we found that cells with distinct copy number profiles were often assigned arbitrarily to SNV clusters due to inconsistent coverage of clone-discriminating SNVs. To address this problem, we integrated haplotype-specific copy number to reassign cells to different clusters. First, we identified the median HSCN profile as well as the mean SNV genotype for each cluster (i.e., the average proportion of SNVs with non-zero alternate reads in each Phertilizer SNV block). Then, for each cell, we computed the distance to each cluster HSCN profile by Euclidean distance, and identified the subset of clusters within a small margin (0.1) of its optimal matching. We then assigned the cell to the cluster in this subset with the most similar SNV genotype to that of the cell (measured by cosine distance). We repeated this process (attempting to reassign all cells, then re-defining cluster HSCN profiles and SNV genotypes) until no cells were assigned to a new cluster (a median of 1 iteration, range 0–12).

#### Reclustering SNVs using generative model

After reassigning cells to clones, to more precisely identify the SNVs that distinguish the copy number-resolved clones, we reassigned SNVs to branches of the Phertilizer tree using a probabilistic generative model of clone pseudobulk read counts. For each clone, alt, ref and total counts were summed across its cells. CNA per SNV was the median total, A and B copy number across the clone’s cells. SNVs were removed if they lacked allele-specific copy number in any clone or were in a region of LOH (A = 0 or B = 0) in any clone.

• **Model:**

Each SNV is assigned to one branch of the tree, or to a “null” branch for artefacts, and to one allele (A or B). The branch is drawn from shared branch probabilities with a flat Dirichlet prior. The allele is drawn uniformly. In clones below the assigned branch, the number of mutated copies m is uniform over 1 to the clone’s copy number of that allele. The expected VAF is 0.99·m/C + 0.005, where C is the clone’s total copy number. In other clones, and for the null branch, m = 0, so the expected VAF is 0.005. Alt counts in each clone follow a beta-binomial distribution with concentration 100, mixed over the allowed values of m.

• **Inference:**

Branch and allele were marginalized by enumeration. Branch probabilities were fit with a mean-field normal guide by SVI: 500 Adam steps, learning rate 0.1, β = (0.8, 0.99). Given the fitted branch probabilities, each SNV’s maximum a posteriori branch was found by discrete inference (`infer_discrete`, temperature 0).

• **Outputs:**

The input tree was the corrected Phertilizer tree. In the output tree, each branch length is the number of SNVs assigned to it. These SNV assignments were also the input to mutational signature fitting with *mmsig*, run per branch.^40^

This model was implemented in Pyro and parameters were inferred using variational inference.

#### Mutational signature extraction

Mutational signatures were extracted using mmsig,^40^ with the SNVs assigned to each branch treated as a separate sample. The available signatures were limited to signatures known to be active in MM including aging-related (SBS1 and SBS5), germinal center (SBS9), APOBEC (SBS2 and SBS13), ROS (SBS18), and SBS8.^11,46^ For patients that underwent treatment, we included melphalan exposure (SBS-MM1) and platinum exposure (SBS31) signatures as appropriate to match their treatment history. Default parameters were used (with the exception of enabling bootstrapping) – this included 1000 iterations and forcing the inclusion of SBS1 and SBS5.

#### Copy Number Event Calling

All three event types were called by one procedure, applied to a per-bin integer CNA between a node and its parent. The procedure was run separately for total copy number and each allele (A, B), and chromosome by chromosome:

1. Whole chromosome. If more than 90% of bins changed in the same direction, the event is a whole-chromosome gain or loss.
2. Arm. Otherwise, if more than 90% of a single arm’s bins changed, the event spans that arm. It extends across the centromere if more than 90% of the 5 Mb pericentromeric bins of the other arm also changed.
3. Segment. Otherwise, the event is the longest run of consecutive changed bins, taking whichever of the longest gain or longest loss was longer. Events are annotated as telomeric or centromeric using 5 Mb windows.

After each event, one copy was added back to (or removed from) the event’s bins, and the steps were repeated until no change remained. A change of more than one copy is therefore called as several stacked events.

Ancestral and clone-specific events.

Clone copy number profiles were the per-bin median of their cells’ allele-specific copy number, restricted to bins with allele-specific calls. Copy number at internal nodes of the clone tree was reconstructed by maximum parsimony (Sankoff), with:

● the root’s parent fixed to the germline state;
● a transition cost of |parent − child|;
● infinite cost for a gain from zero copies;
● no WGD on any branch.

Reconstruction was done separately for total, A and B copy number. Events were called from child-minus-parent changes on every branch. Events on the root branch (germline to the most recent common ancestor of all tumor cells) are ancestral. Events on other branches are clone-specific. For cohort summaries we kept allele-specific events (A or B) of at least 15 Mb, excluding chromosome Y. Each event type (chromosome, arm) was counted at most once per patient.

Cell-specific events.

Each cell was compared with a consensus profile of its own clone:

1. Consensus profile. The clone’s mean A and B copy number per bin, rounded to the nearest integer. Values strictly between 0 and 1 were rounded up to 1, so that no cell is called as gaining from zero copies. Total copy number was A + B.
2. Per-cell events. The cell’s change relative to the consensus was computed per bin for total, A and B copy number, using bins with allele-specific calls. Events were called with the procedure above.
3. Filtering. Events were kept if they were longer than 15 Mb and more than 50% of their length lay in valid bins (not blacklisted, with allele-specific calls). Problem, outlier and WGD cells were removed. An allele-specific event was dropped if it was entirely contained in a total copy number event in the same cell. The retained set is therefore total copy number events plus allele-specific events that a total change does not explain, such as copy-neutral LOH.
4. Merging recurrent events. Within a clone, events of the same chromosome and direction were linked if their overlap was more than 90% of the longer event’s length. Connected components of linked events were merged into one event, recording the number of cells carrying it. Merged events in at most 10 cells were taken as cell-specific.
5. Compound events. A cell-specific event was flagged as compound (overlapping a clonal event) if the clone’s consensus copy number over the event differed from germline for total, A or B copy number.

Outlier cells.

Outlier cells carry many alterations that no other cell shares. They were identified as follows: 1. For each cell, the nearest other cell was found by L1 distance over the allele specific A and B profiles. 2. A three-node tree was built: germline root → common ancestor → (cell, nearest neighbour). 3. The ancestor’s copy number was reconstructed by parsimony, as described in *<u>Copy Number Event Calling</u>*. Events were called on the branch leading to the cell. A cell was an outlier if it carried at least 5 allele-specific chromosome- or arm-level events of at least 10 Mb on that branch.

WGD cells.

WGD cells carry at least 15 whole-chromosome allele-specific gain events (≥ 10 Mb) relative to their own clone. These were counted from the unfiltered cell-specific events calculated as per *<u>Copy Number Event Calling</u>*.

#### Hyperdiploid cells and clones

A cell or clone was classified as hyperdiploid using the eight odd chromosomes typically gained in hyperdiploid myeloma (3, 5, 7, 9, 11, 15, 19 and 21). Calls used integer total copy number, excluding blacklisted bins and bins with no copy number call. For each of these chromosomes we computed the fraction of bins with total copy number ≥ 3. A chromosome was called gained if this fraction was above 0.8. A cell was hyperdiploid if at least two of the eight chromosomes were gained. WGD cells were not considered, because a doubled genome reads as a gain of every chromosome. A patient’s hyperdiploidy was called ancestral if all of its clones of at least 5 cells were hyperdiploid, and clone-specific if some were. Otherwise it was called cell-specific if at least one hyperdiploid cell lay outside any hyperdiploid clone and more than half of the bins in which the cell differed from its closest non-hyperdiploid clone lay in gained hyperdiploid chromosomes. This last condition excludes noisy cells whose hyperdiploid gains are a small part of genome-wide changes. The fraction of hyperdiploid cells per patient (Figure 1B) counts the hyperdiploid cells in hyperdiploid clones and the cell-specific hyperdiploid cells.

#### Mutation timing

CNA gains were timed relative to SNVs with a Bayesian mixture model of SNV read counts implemented using Pyro. The model can be seen as a Bayesian reimplementation of MutationTimeR.^72^ This was done for each chromosome and each allele-specific copy number state (major/minor = 2/0, 2/1, 3/0 or 3/1) with at least 10 SNVs. APOBEC-context SNVs (C>T or C>G substitutions at TCW motifs) were excluded as were SNVs with < 10 total depth. Alt and ref counts were summed across cells and each SNV’s major and minor copy number was the median across cells. Every combination of timing epoch and mutated copy defines a latent state with an expected VAF. For a 2/1 segment, for example: an SNV before the gain has VAF 2/3 if it is on the gained allele and 1/3 otherwise, an SNV after the gain is on one of three copies (VAF 1/3), and a false-positive or absent component has VAF 0.01. <u>Model</u>: Mixture weights over epochs (including the absent component) have a flat Dirichlet prior. Each SNV’s latent state is drawn in proportion to the total weight of its epoch. An epoch with c copies contributes c times as many SNVs per unit of molecular time. Alt counts follow a beta-binomial distribution around the state’s expected VAF (concentration 100). The discrete states were marginalised by enumeration. <u>Inference</u>: We fit a mean-field normal guide on the epoch weights by stochastic variational inference: 200 Adam steps, learning rate 0.1, β = (0.8, 0.99), seed 1. We drew 100 posterior samples of the epoch weights. These were renormalised over the non-absent epochs, giving the posterior fraction of mutations that occurred before the gain (epoch 0), between gains, or after.

#### Calling IG Translocations

<u>Read extraction</u>. For each patient, we extracted reads from three IG loci in two BAMs: the merged DLP tumor BAM (all cells, from the Mondrian alignment) and the matched normal BAM. The loci (GRCh37) were:

● IGH: chr14:106,052,774–107,288,051
● IGL: chr22:22,380,000–23,266,000
● IGK: chr2:89,131,589–90,274,600

We used ‘samtools view’, excluding duplicate reads (’-F 1024’) and keeping reads with mapping quality ≥ 15.

<u>IgCaller with single-cell output</u>. IG rearrangements were called with IgCaller^73^ (v1.4-beta, ‘-V hg19 -C ensembl’). We used a modified version (github.com/amcpherson/IgCaller) that adds a single-cell mode (’--singleCell’):

● The cell barcode (’CB’ tag) of each read is recorded.
● For each oncogenic IG rearrangement in the final call set, every barcoded read supporting it is reported with its cell barcode. A read supports a call if both ends have the same orientation as the call, the IG-side position is within 200 bp of the call, and the partner-side position is within 1,000 bp.
● A numeric event identifier links the calls to their supporting reads.

All other IgCaller parameters were left at their defaults:

● Mapping quality (oncogenic IG): ≥ 15
● Tumor reads required: ≥ 5 (≥ 10 for PASS)
● Normal reads allowed: ≤ 2
● Panel-of-normals count: ≤ 2

Assigning translocations to clones.

For patients with a known canonical IGH translocation from clinical FISH, we kept the IgCaller oncogenic rearrangements matching the expected partner and summed their supporting reads. We matched each read’s barcode to a cell and its clone, and counted supporting reads per clone. Counts were normalised by the total coverage depth of the clone’s cells. Only NDMM and RRMM were analyzed.

#### High-resolution reclustering and subclustering of 93808 chromothripsis

<u>High-resolution read counts:</u> Reads with mapping quality ≥ 20 were counted per cell in 50 kb bins (’hmmcopy_utils readcounter’) from the merged tumor BAM. <u>Bin bias from normal cells</u> Diploid normal cells were identified by clustering HMMcopy profiles of cells with quality > 0.75 (diagonal Gaussian mixture, k = 10), excluding control cells. A per-bin bias was computed as the normal cells’ summed read counts, scaled to mean 1. Bins with zero bias were removed. <u>Normalisation</u>. For each tumor cell (quality > 0.75): 1. Counts were scaled to a mean of 1 across bins. 2. Each bin was divided by its bias. 3. The profile was rescaled to integer copy number. The scale factor was the median ratio of corrected value to the 500 kb integer copy number state of the containing bin, over bins with state > 0. <u>Integer-aware clustering</u>. Cells were clustered on the normalised 50 kb profiles of the chromosomes of interest (chromosomes 13, 16 and 17 for 93808). We used agglomerative clustering that merges, at each step, the pair of clusters minimising: Ward increase in within-cluster sum of squares + λ × change in non-integer penalty. The non-integer penalty of a cluster is the summed squared distance of its centroid from the nearest integer vector, so merges whose centroids lie close to integer copy number states are favoured. We used λ = 5 and cut the tree at 80 clusters. Clusters of at least 5 cells were kept. <u>Cluster profiles</u>. For each kept cluster, the mean profile was segmented into integer states with a 12-state Gaussian HMM, used primarily for visualization, with the following parameters: a Dirichlet transition prior with diagonal weight 50, noise standard deviation increasing linearly with state, and a free ploidy scale factor.

#### ClonoSEQ clonotypes in single cells for patient MAYO_004

ClonoSEQ reported three dominant B-cell receptor sequences for MAYO_004: two IGH sequences (A, 149 bp; B, 128 bp) and one IGL sequence (C, 58 bp). In each sequence we defined a junction region that distinguishes the clonotype from germline V(D)J sequence:

| **Sequence** | **Locus** | **Length** | **Junction region** |
|---|---|---|---|
| A | IGH | 149 bp | 92–118 |
| B | IGH | 128 bp | 75–87 |
| C | IGL | 58 bp | 25–26 |

[utbl1]

Alignment.

Raw paired-end FASTQ files for every cell of the MAYO_004 DLP library (130028A, two sequencing runs) were aligned to the three sequences with minimap2 (v2.30; ‘-x sr -a -N 1000’). We kept mapped alignments that overlapped the junction region and extended more than 4 bp beyond both of its ends, so that every retained read spans the clonotype-defining junction. <u>Counting</u>. For each cell we counted unique read names supporting each clonotype. We then used these counts to estimate the clonotype associated with each Phertilizer clone.

#### Association between SVs and SNVs

SV filtering.

Somatic breakpoints were called per library with deStruct (Mondrian) and combined per patient. Breakpoints were kept if they met all of the following:

1. Each breakend had less than 50% overlap with blacklisted regions and mappability above 0.1.
2. At least 3 unique supporting reads.
3. Not both breakends within the same IG locus (IGH, IGK or IGL ± 50 kb). These were treated as physiological V(D)J or class-switch recombination.
4. Not recurrent: no breakpoint in another patient had both breakends on the same chromosomes and within 1 kb (either orientation). Recurrent breakpoints were treated as germline or artefactual.
5. At least one supporting read from cells assigned to a clone.

A breakpoint was considered present in a clone if at least one supporting read came from that clone’s cells.

Complex SVs.

Breakpoints were nodes of a graph. Two breakpoints were connected if any of their breakends lay within 100 kb of each other on the same chromosome and they were present in at least one common clone. Connected components with more than two breakpoints were called complex SVs.

Stability across clones.

For each complex SV breakend and each clone, copy number was summarised over the 5 bins on each side: the median, the fraction of bins at the median, and the fraction of bins blacklisted. A breakend was high confidence in a clone if, on both sides, at least 50% of bins were at the median and at most 20% were blacklisted. A breakpoint was heterogeneous if both its breakends were high confidence in all clones, and the copy number step across a breakend (downstream minus upstream median) varied across clones. A complex SV with any heterogeneous breakpoint was called **unstable**. Otherwise it was **stable**.

APOBEC and clustered SNVs.

APOBEC SNVs were C>T (SBS2) or C>G (SBS13) substitutions at TCA or TCT, including reverse complements. In the SV association analysis, SNVs were limited to those with more than 2 alt reads in at least one clone. An SNV was clustered if the nearest other SNV was within 1 kb.

SV–SNV association.

An SV and an SNV were adjacent if the SNV lay within 10 kb of either breakend. The seven NDMM and RRMM patients with complex SVs were analyzed (96548, 93808, 80408, 89016, 52914, 81228, 89588). Three comparisons were made:

1. *Simple vs complex SVs*. For each patient we computed the proportion of simple and of complex SVs with an adjacent SNV. The two were compared across patients with a paired Wilcoxon signed-rank test.
2. *SNV classes*. We computed the proportion of SNVs adjacent to an SV for four classes: other, APOBEC, kataegic, and kataegic APOBEC. Classes were compared with a Friedman test and paired Wilcoxon tests, with Holm correction.
3. *Shared clonal distribution*. For each adjacent SNV–SV pair, we asked whether the set of clones carrying the SNV was identical to the set carrying the SV. The observed match rate was compared with a null in which SNV clone sets were permuted among pairs within each patient (10,000 permutations; one-sided). Per-patient p-values were corrected by Benjamini–Hochberg.

#### Chromosomal instability features and clinical outcome

Features.

For each patient we computed two groups of features.

*Cell-specific event rates* (see Section **Copy Number Event Calling**): the number of merged cell-specific events of each type, divided by the number of analyzed cells. Event types were:

● arm gain, arm loss;
● whole-chromosome gain, whole-chromosome loss;
● segmental gain, segmental loss;
● hyperdiploid-chromosome gain, other-chromosome gain;
● 1q gain, 16q loss;
● compound versions of the arm, chromosome and segment events.

*Patient-level features*:

● outlier cell fraction and WGD cell fraction;
● hyperdiploid cell fraction;
● numbers of stable and unstable complex SVs;
● total and clustered APOBEC SNV counts;
● median fraction of the genome altered (FGA) per cell.

Tests:

● *Event counts*: negative-binomial regression with log(number of analysed cells) as offset and outcome group as a binary covariate.
● *Outlier and WGD cell counts*: binomial regression out of all non-problem cells.

For both regressions, the likelihood-ratio statistic for outcome was compared with its exact permutation distribution over all relabellings that keep group sizes fixed.

- ● *Other patient-level features*: two-sided Mann–Whitney U tests. P-values for all features were corrected together by Benjamini–Hochberg.

#### 10x scCNV data analysis QC and filtering

Data. 10x Single Cell CNA (Cell Ranger DNA) outputs from^37^ were downloaded and filtered . We used the per-cell metrics, raw and normalized bin counts, and copy number calls.

QC features.

For each cell we computed 22 features (excluding non-mappable and zero-GC bins):

● *Cell Ranger DNA metrics*: effective depth of coverage, effective reads per Mb, estimated CNA resolution, fraction of duplicate reads, raw and normalized MAPD and DIMAPD, high-DIMAPD and noisy flags, ploidy confidence
● *Agreement of counts with integer states*: variance of the autosomal state; the same after removing the 10% of bins with the largest copy–state discrepancy; mean absolute and squared copy–state differences scaled by ploidy; Pearson dispersion of counts around state × reads-per-copy
● *S-phase signal*: Spearman correlation of state and of copy with replication timing
● *Breakpoints*: number of copy number breakpoints; breakpoints unique to the cell; median prevalence across cells of the cell’s breakpoints
● *Odd-state segments*: length of the longest segment in an odd copy number state (1, 3 or 5)

Training set.

Cells from 12 datasets (12 patients) were labelled by hand in an interactive viewer. Each cell’s copy number profile was shown beside 100 randomly chosen cells from the same dataset and labelled high quality, low quality, doubled, or skip. Labelled cells were 851 high quality, 655 low quality and 55 doubled (1,561 in total); skipped cells were discarded.

Classifier.

A random forest classifier was trained on all labelled cells (300 trees; class weights 0.5, 0.4 and 0.1 for high quality, low quality and doubled).

<u>Automated cell calling</u>. A cell was removed if any of the following held:

● mean copy number state < 1.25 (haploid-like profile);
● fewer than 100,000 reads;
● flagged as high-DIMAPD or noisy by Cell Ranger DNA;
● not classified as high quality.

Defaults could be overridden by per-dataset thresholds. Cells whose longest non-diploid segment was shorter than 20 Mb were called normal and removed. For males, chrX was counted as diploid at one copy. The remaining tumor cells were used for downstream analysis.

#### CNA calling and classification

Tumor cells passing quality control filters were assessed for arm-level CNAs. For each high-quality single cell, arm-level alterations were called by adapting a previously established framework for NDMM bulk WGS onto single cell resolution.^8^ For NDMM samples with 10x scCNV data, deletions or amplifications were defined when >=60% of a chromosome arm was affected, and alterations spanning both arms were classified as whole-chromosome gains or losses. For acrocentric chromosomes, due to sparse coverage on the p-arm, alterations on the q-arm were evaluated as whole-chromosome events. Hyperdiploid status was determined using a corresponding threshold, requiring gains in hyperdiploid chromosomes.

To classify CNAs as clonal or subclonal, the cells of each patient were clustered on integer copy number using a Gaussian mixture model (10–20 clusters, with the number chosen by Bayesian information criterion), and clusters of at least 6 cells were retained. CNAs present in ≥80% of the cells in retained clusters were classified as clonal. Otherwise, CNAs present in ≥60% of the cells of at least one retained cluster were classified as subclonal events restricted to that lineage.

#### WGD cells in scCNV data

WGD cells in the scCNV data were identified from total copy number, because allele-specific calls were not available. For each library, the reference ploidy was defined as the lowest peak in the distribution of tumor cell ploidy (mean copy number) that contained at least 10% of cells. Tumor cells that passed quality control and had a ploidy of at least 1.6 times the reference were considered candidate WGD cells.

Doublets of two different cells can also have a near-doubled ploidy. To identify these, the tumor cells of each patient were clustered on integer copy number in 500 kb bins using a Gaussian mixture model (10–20 clusters, with the number chosen by Bayesian information criterion). Clusters of at least 5 cells with a median ploidy of 0.75–1.3 times the reference were used as reference clones. For each candidate, the median copy number of each autosomal arm was rescaled and compared with two models: (i) the profile of a single reference clone multiplied by two, or by the nearest integer for candidates of higher ploidy; and (ii) for candidates closest to a twofold ploidy, the sum of the profiles of two different reference clones, or of one reference clone and a normal diploid cell. A candidate was excluded as a likely doublet if the best two-cell model had a root mean square error below 0.25 copies and below 0.6 times that of the best single-clone model. The remaining candidates were called WGD cells.

WGD was called subclonal when a population of WGD cells in a patient shared a similar copy number profile (120 cells in one patient), and cell-specific otherwise (1–7 cells per patient). For NDMM, only samples collected at diagnosis were analyzed (66 patients). Total copy number cannot distinguish an exact genome doubling from a G2/M-phase cell or a doublet of two cells from the same clone, so WGD cells without additional arm-level changes may include such cells.

## Data availability

All scWGS DLP+ sequencing data are currently uploading on dbgap. scCNV are available: https://doi.org/10.7910/DVN/FT1ZGK^37^

## Bulk WGS data are available on EGAD00001011132

Paper analysis code repo available: https://github.com/amcpherson/myeloma_dlp_paper

## REFERENCES

1 Maura, F., Bolli, N., Rustad, E. H., Hultcrantz, M., Munshi, N. & Landgren, O. Moving From Cancer Burden to Cancer Genomics for Smoldering Myeloma: A Review. JAMA Oncol 6, 425–432 (2020). 10.1001/jamaoncol.2019.4659

2 Maura, F., Samur, M. & Munshi, N. Evolution of multiple myeloma from a genomic perspective. Blood 147, 1423–1432 (2026). 10.1182/blood.2024026313

3 Morgan, G. J., Walker, B. A. & Davies, F. E. The genetic architecture of multiple myeloma. Nat Rev Cancer 12, 335–348 (2012). 10.1038/nrc3257

4 Aktas Samur, A., et al. Genomically Smoldering Multiple Myeloma Is Not a Distinct Entity But a Collection of Monoclonal Gammopathy of Undetermined Significance or Multiple Myeloma. J Clin Oncol 44, 321–334 (2026). 10.1200/JCO-25-00289

5 Alberge, J. B. et al. Genomic landscape of multiple myeloma and its precursor conditions. Nat Genet (2025). 10.1038/s41588-025-02196-0

6 Bolli, N. et al. Genomic patterns of progression in smoldering multiple myeloma. Nat Commun 9, 3363 (2018). 10.1038/s41467-018-05058-y

7 Dutta, A. K. et al. MinimuMM-seq: Genome Sequencing of Circulating Tumor Cells for Minimally Invasive Molecular Characterization of Multiple Myeloma Pathology. Cancer Discov 13, 348–363 (2023). 10.1158/2159-8290.CD-22-0482

8 Maura, F. et al. Genomics Define Malignant Transformation in Myeloma Precursor Conditions. J Clin Oncol 44, 188–199 (2026). 10.1200/JCO-25-01733

9 Maura, F. et al. Genomic landscape and chronological reconstruction of driver events in multiple myeloma. Nat Commun 10, 3835 (2019). 10.1038/s41467-019-11680-1

10 Maura, F. et al. Temporal genomic dynamics shape clinical trajectory in multiple myeloma. Nat Genet (2025). 10.1038/s41588-025-02292-1

11 Rustad, E. H. et al. Timing the initiation of multiple myeloma. Nat Commun 11, 1917 (2020). 10.1038/s41467-020-15740-9

12 Bustoros, M. et al. Genomic Profiling of Smoldering Multiple Myeloma Identifies Patients at a High Risk of Disease Progression. J Clin Oncol 38, 2380–2389 (2020). 10.1200/JCO.20.00437

13 Boyle, E. M. et al. The molecular make up of smoldering myeloma highlights the evolutionary pathways leading to multiple myeloma. Nat Commun 12, 293 (2021). 10.1038/s41467-020-20524-2

14 Diamond, B. et al. Convergent Evolution Towards CD38 Biallelic Loss Is a Recurrent Mechanism of Resistance to Anti-CD38 Antibodies in Multiple Myeloma. Blood 144, 592–592 (2024). 10.1182/blood-2024-201056

15 Lee, H. et al. Multimodal antigenic escape to GPRC5D-targeted T cell engagers in multiple myeloma. Nat Med (2026). 10.1038/s41591-025-04175-8

16 Lee, H. et al. Mechanisms of antigen escape from BCMA- or GPRC5D-targeted immunotherapies in multiple myeloma. Nat Med 29, 2295–2306 (2023). 10.1038/s41591-023-02491-5

17 Ansari-Pour, N. et al. Whole-genome analysis identifies novel drivers and high-risk double-hit events in relapsed/refractory myeloma. Blood 141, 620–633 (2023). 10.1182/blood.2022017010

18 Gooding, S. et al. Multiple cereblon genetic changes are associated with acquired resistance to lenalidomide or pomalidomide in multiple myeloma. Blood 137, 232–237 (2021). 10.1182/blood.2020007081

19 Maura, F. et al. Genomic Classification and Individualized Prognosis in Multiple Myeloma. *J Clin Oncol*, JCO2301277 (2024). 10.1200/JCO.23.01277

20 Rustad, E. H. et al. Revealing the impact of structural variants in multiple myeloma. Blood Cancer Discov 1, 258–273 (2020). 10.1158/2643-3230.bcd-20-0132

21 Skerget, S. et al. Comprehensive molecular profiling of multiple myeloma identifies refined copy number and expression subtypes. Nat Genet 56, 1878–1889 (2024). 10.1038/s41588-024-01853-0

22 Misund, K. et al. MYC dysregulation in the progression of multiple myeloma. Leukemia 34, 322–326 (2020). 10.1038/s41375-019-0543-4

23 Magrangeas, F. et al. Molecular predictors of minimal residual disease in newly diagnosed multiple myeloma treated with quadruplet therapy. Nat Med (2026). 10.1038/s41591-026-04692-0

24 Samur, M. K. et al. Genome-Wide Somatic Alterations in Multiple Myeloma Reveal a Superior Outcome Group. J Clin Oncol 38, 3107–3118 (2020). 10.1200/JCO.20.00461

25 Samur, M. K. et al. Development of hyperdiploidy starts at an early age and takes a decade to complete. Blood 145, 520–525 (2025). 10.1182/blood.2024025250

26 Alexandrov, L. B. et al. The repertoire of mutational signatures in human cancer. Nature 578, 94–101 (2020). 10.1038/s41586-020-1943-3

27 Bolli, N. et al. Heterogeneity of genomic evolution and mutational profiles in multiple myeloma. Nat Commun 5, 2997 (2014). 10.1038/ncomms3997

28 Walker, B. A. et al. APOBEC family mutational signatures are associated with poor prognosis translocations in multiple myeloma. Nat Commun 6, 6997 (2015). 10.1038/ncomms7997

29 Cohen, Y. C. et al. Identification of resistance pathways and therapeutic targets in relapsed multiple myeloma patients through single-cell sequencing. Nat Med 27, 491–503 (2021). 10.1038/s41591-021-01232-w

30 Ledergor, G. et al. Single cell dissection of plasma cell heterogeneity in symptomatic and asymptomatic myeloma. Nat Med 24, 1867–1876 (2018). 10.1038/s41591-018-0269-2

31 Zada, M. et al. A single-cell atlas of multiple myeloma defines malignant archetypes and proliferative states. Nat Genet 58, 2254–2269 (2026). 10.1038/s41588-026-02725-5

32 Cirrincione, A. M. et al. The biological and clinical impact of deletions before and after large chromosomal gains in multiple myeloma. Blood (2024). 10.1182/blood.2024024299

33 McPherson, A. et al. Ongoing genome doubling shapes evolvability and immunity in ovarian cancer. Nature 644, 1078–1087 (2025). 10.1038/s41586-025-09240-3

34 Laks, E. et al. Clonal Decomposition and DNA Replication States Defined by Scaled Single-Cell Genome Sequencing. Cell 179, 1207–1221 e1222 (2019). 10.1016/j.cell.2019.10.026

35 Salehi, S. et al. Clonal fitness inferred from time-series modelling of single-cell cancer genomes. Nature 595, 585–590 (2021). 10.1038/s41586-021-03648-3

36 Williams, M. J. et al. Luminal breast epithelial cells of BRCA1 or BRCA2 mutation carriers and noncarriers harbor common breast cancer copy number alterations. Nat Genet 56, 2753–2762 (2024). 10.1038/s41588-024-01988-0

37 Lannes, R. et al. In Multiple Myeloma, High-Risk Secondary Genetic Events Observed at Relapse Are Present From Diagnosis in Tiny, Undetectable Subclonal Populations. J Clin Oncol 41, 1695–1702 (2023). 10.1200/JCO.21.01987

38 Rajkumar, S. V. et al. International Myeloma Working Group updated criteria for the diagnosis of multiple myeloma. Lancet Oncol 15, e538–548 (2014). 10.1016/S1470-2045(14)70442-5

39 Weber, L. L., Zhang, C., Ochoa, I. & El-Kebir, M. Phertilizer: Growing a clonal tree from ultra-low coverage single-cell DNA sequencing of tumors. PLoS Comput Biol 19, e1011544 (2023). 10.1371/journal.pcbi.1011544

40 Rustad, E. H. et al. mmsig: a fitting approach to accurately identify somatic mutational signatures in hematological malignancies. Commun Biol 4, 424 (2021). 10.1038/s42003-021-01938-0

41 Maclachlan, K. H. et al. IMS-IMWG 2025 consensus genomic staging predicts outcomes with daratumumab-based quadruplet regimens for NDMM. Blood Adv 10, 2616–2625 (2026). 10.1182/bloodadvances.2025018537

42 Maura, F. et al. Genomic and immune signatures predict clinical outcome in newly diagnosed multiple myeloma treated with immunotherapy regimens. Nat Cancer 4, 1660–1674 (2023). 10.1038/s43018-023-00657-1

43 Rasche, L. et al. Spatial genomic heterogeneity in multiple myeloma revealed by multi-region sequencing. Nat Commun 8, 268 (2017). 10.1038/s41467-017-00296-y

44 Rasche, L. et al. The spatio-temporal evolution of multiple myeloma from baseline to relapse-refractory states. Nat Commun 13, 4517 (2022). 10.1038/s41467-022-32145-y

45 Bustoros, M. et al. Genetic subtypes of smoldering multiple myeloma are associated with distinct pathogenic phenotypes and clinical outcomes. Nat Commun 13, 3449 (2022). 10.1038/s41467-022-30694-w

46 Maura, F. et al. A practical guide for mutational signature analysis in hematological malignancies. Nat Commun 10, 2969 (2019). 10.1038/s41467-019-11037-8

47 Maura, F. et al. Biological and prognostic impact of APOBEC-induced mutations in the spectrum of plasma cell dyscrasias and multiple myeloma cell lines. Leukemia (2017). 10.1038/leu.2017.345

48 Petljak, M. et al. Characterizing Mutational Signatures in Human Cancer Cell Lines Reveals Episodic APOBEC Mutagenesis. Cell 176, 1282–1294 e1220 (2019). 10.1016/j.cell.2019.02.012

49 Maura, F. et al. The mutagenic impact of melphalan in multiple myeloma. Leukemia, 1–6 (2021).

50 Weinhold, N. et al. Clonal selection and double-hit events involving tumor suppressor genes underlie relapse in myeloma. Blood 128, 1735–1744 (2016). 10.1182/blood-2016-06-723007

51 Walker, B. A. et al. Identification of novel mutational drivers reveals oncogene dependencies in multiple myeloma. Blood 132, 587–597 (2018). 10.1182/blood-2018-03-840132

52 Avet-Loiseau, H. et al. International Myeloma Society/International Myeloma Working Group Consensus Recommendations on the Definition of High-Risk Multiple Myeloma. J Clin Oncol 43, 2739–2751 (2025). 10.1200/JCO-24-01893

53 Jamal-Hanjani, M. et al. Tracking the Evolution of Non-Small-Cell Lung Cancer. N Engl J Med 376, 2109–2121 (2017). 10.1056/NEJMoa1616288

54 Funnell, T. et al. Single-cell genomic variation induced by mutational processes in cancer. Nature 612, 106–115 (2022). 10.1038/s41586-022-05249-0

55 Yap, T. A., Manning, H. C., Sapra, P., Mills, G. B. & O’Connor, M. J. Targeting genomic instability in cancer. Cell 189, 2278–2306 (2026). 10.1016/j.cell.2026.03.035

56 Bergsagel, P. L., Chesi, M., Nardini, E., Brents, L. A., Kirby, S. L. & Kuehl, W. M. Promiscuous translocations into immunoglobulin heavy chain switch regions in multiple myeloma. Proc Natl Acad Sci U S A 93, 13931–13936 (1996).

57 Chesi, M., Bergsagel, P. L., Brents, L. A., Smith, C. M., Gerhard, D. S. & Kuehl, W. M. Dysregulation of cyclin D1 by translocation into an IgH gamma switch region in two multiple myeloma cell lines. Blood 88, 674–681 (1996).

58 Chesi, M. et al. Frequent translocation t(4;14)(p16.3;q32.3) in multiple myeloma is associated with increased expression and activating mutations of fibroblast growth factor receptor 3. Nat Genet 16, 260–264 (1997). 10.1038/ng0797-260

59 Kyle, R. A. & Greipp, P. R. Smoldering multiple myeloma. N Engl J Med 302, 1347–1349 (1980). 10.1056/NEJM198006123022405

60 Kyle, R. A. et al. Long-Term Follow-up of Monoclonal Gammopathy of Undetermined Significance. N Engl J Med 378, 241–249 (2018). 10.1056/NEJMoa1709974

61 Landgren, O. et al. Pesticide exposure and risk of monoclonal gammopathy of undetermined significance in the Agricultural Health Study. Blood 113, 6386–6391 (2009). 10.1182/blood-2009-02-203471

62 Keats, J. J. et al. Clonal competition with alternating dominance in multiple myeloma. Blood 120, 1067–1076 (2012). 10.1182/blood-2012-01-405985

63 Landau, H. J. et al. Accelerated single cell seeding in relapsed multiple myeloma. Nat Commun 11, 3617 (2020). 10.1038/s41467-020-17459-z

64 Gao, T. et al. Haplotype-aware analysis of somatic copy number variations from single-cell transcriptomes. Nat Biotechnol 41, 417–426 (2023). 10.1038/s41587-022-01468-y

65 Botrugno, O. A. & Tonon, G. Genomic Instability and Replicative Stress in Multiple Myeloma: The Final Curtain? Cancers (Basel) 14 (2021). 10.3390/cancers14010025

66 Maclachlan, K. H. et al. Copy number signatures predict chromothripsis and clinical outcomes in newly diagnosed multiple myeloma. Nat Commun 12, 5172 (2021). 10.1038/s41467-021-25469-8

67 Maura, F. et al. Plasma cell identity escape is associated with resistance to anti-BCMA T cell-redirecting therapy in multiple myeloma. Nat Genet (2026). 10.1038/s41588-026-02869-4

68 Medina-Martinez, J. S. et al. Isabl Platform, a digital biobank for processing multimodal patient data. BMC Bioinformatics 21, 549 (2020). 10.1186/s12859-020-03879-7

69 Cibulskis, K. et al. Sensitive detection of somatic point mutations in impure and heterogeneous cancer samples. Nat Biotechnol 31, 213–219 (2013). 10.1038/nbt.2514

70 Satas, G., Myers, M. A., McPherson, A. & Shah, S. P. Inferring active mutational processes in cancer using single cell sequencing and evolutionary constraints. bioRxiv, 2025.2002.2024.639589 (2025). 10.1101/2025.02.24.639589

71 Ding, J. et al. Feature-based classifiers for somatic mutation detection in tumour-normal paired sequencing data. Bioinformatics 28, 167–175 (2012). 10.1093/bioinformatics/btr629

72 Gerstung, M. et al. The evolutionary history of 2,658 cancers. Nature 578, 122–128 (2020). 10.1038/s41586-019-1907-7

73 Nadeu, F. et al. IgCaller for reconstructing immunoglobulin gene rearrangements and oncogenic translocations from whole-genome sequencing in lymphoid neoplasms. Nat Commun 11, 3390 (2020). 10.1038/s41467-020-17095-7

74 Kaufmann, T. L. et al. MEDICC2: whole-genome doubling aware copy-number phylogenies for cancer evolution. Genome Biol 23, 241 (2022). 10.1186/s13059-022-02794-9

