## Supplementary Figures for "Multiclonal evolution and ongoing genomic instability in multiple myeloma"

**Supplementary Figure 1: DLP sequencing statistics.** **A)** Number of malignant cells sequenced for each patient. **B)** Distribution of coverage depths for each patient. **C)** Total coverage depth of malignant cells for each patient.

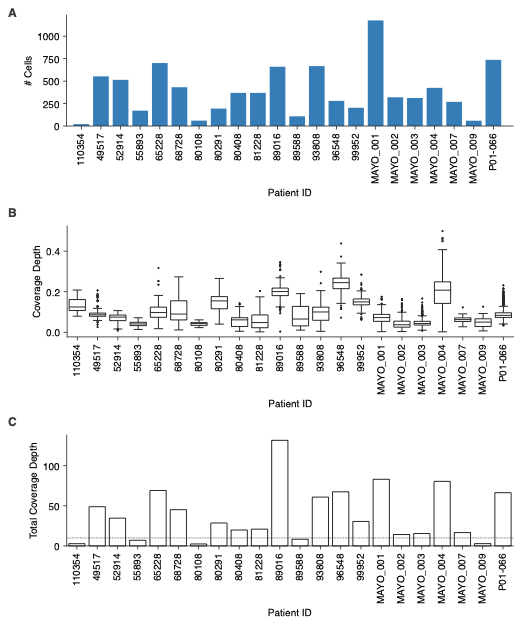

**Supplementary Figure 2. Classifying copy-number events in DLP+ data as ancestral, clone-specific or cell-specific. A)** Single-cell copy-number heatmaps for patient 89016. Each row is one cell and each column a genomic bin, ordered by chromosome. **(B)** Schematic of the hierarchy used to classify events. **(C)** Examples of each class in patient 89016.

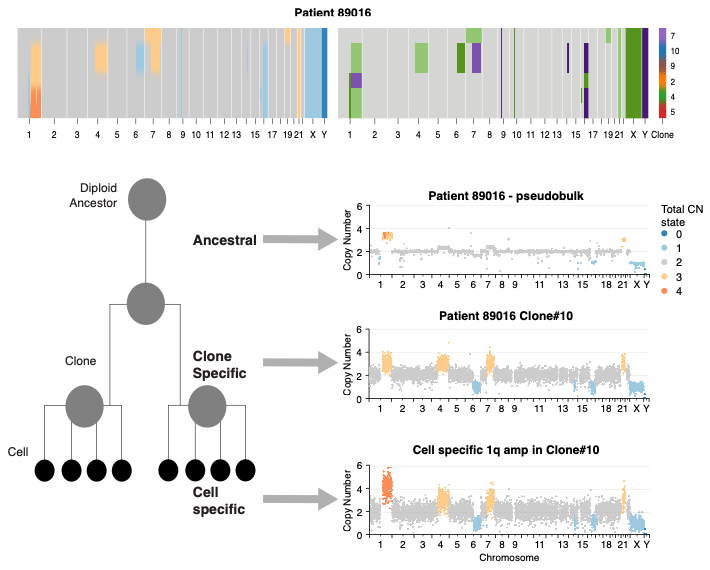

**Supplementary Figure 3: Concordance of somatic mutations between bulk and single-cell sequencing across [n = 13] samples.** The top annotation shows, for each sample, the number of single cells sequenced, the mean single-cell coverage depth (×), and the mean bulk sequencing depth (×). Grey shading is scaled within each row, so darker tiles mark higher values for that metric. **(A)** Number of somatic mutations per sample that were shared (blue; detected in both bulk and single-cell data) or unshared (yellow; [detected in bulk only / in only one dataset]). The total number of mutations is shown above each bar. **(B)** The same data as in (A), shown as the fraction of each sample’s mutations, with the percentage of shared mutations above each bar. **(C)** Number of shared and unshared mutations in multiple myeloma driver genes **(D)** The same data as in (C), shown as fractions.

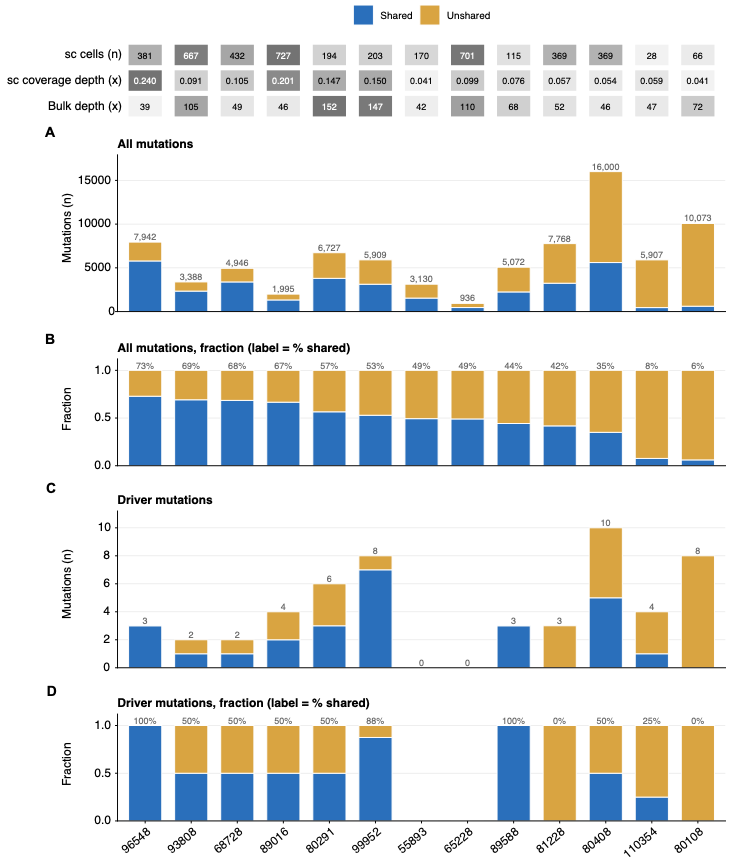

**Supplementary Figure 4: Hyperdiploid cells.** A) Total copy number profiles of every cell-specific hyperdiploid cell in the three DLP+ patients without a hyperdiploid clone: 81228 (2 cells), MAYO_002 (5) and MAYO_004 (1). Cell-specific hyperdiploid cells lie outside any hyperdiploid clone, and most of the bins in which they differ from their closest non-hyperdiploid clone lie in gained hyperdiploid chromosomes; WGD cells are excluded (Methods). B) Hyperdiploid cells identified in an external cohort of 66 NDMM with 10X CNV data.

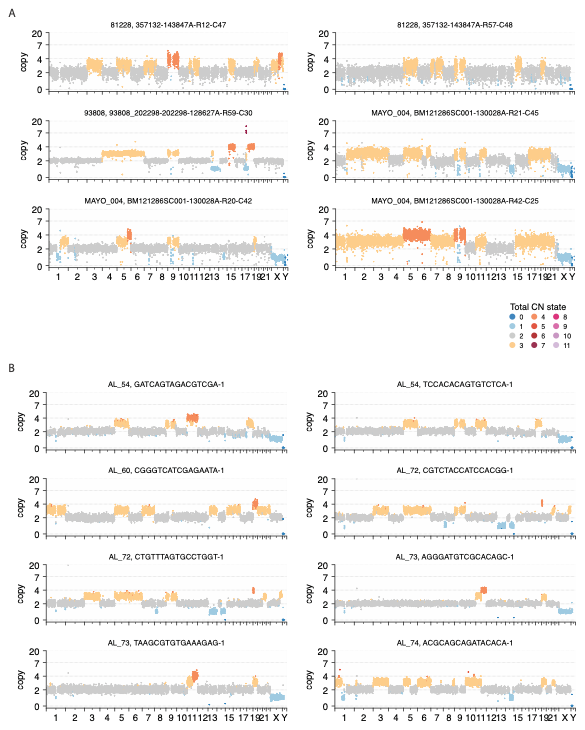

**Supplementary Figure 5: Clone signature trees for each patient.** Branch lengths denote the number of SNVs assigned to the branch, and colors denote inferred signature proportions for branch specific SNVs. Circles on each leaf are scaled according to the fraction of cells assigned to that leaf. HY (hyperdiploid) annotation reflects the branches/clones characterized by this distinct copy number profile.

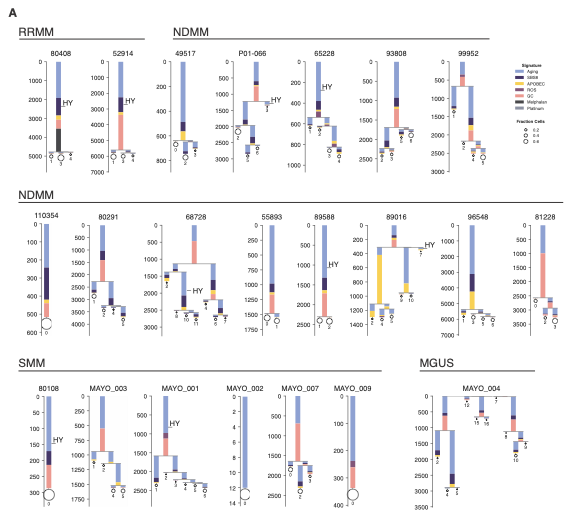

**Supplementary Figure 6: Prevalence of 1q gain in a 10X CNV Cohort (n=66).** Counts of cells with full or partial gain (3 copies) or amplification (>3 copies) of 1q split by whether the patient has clonal (≥95% of cells), subclonal (5–95%) and low-prevalence (<5%) 1q events. Cell counts for samples with no detectable 1q gain event are also shown.

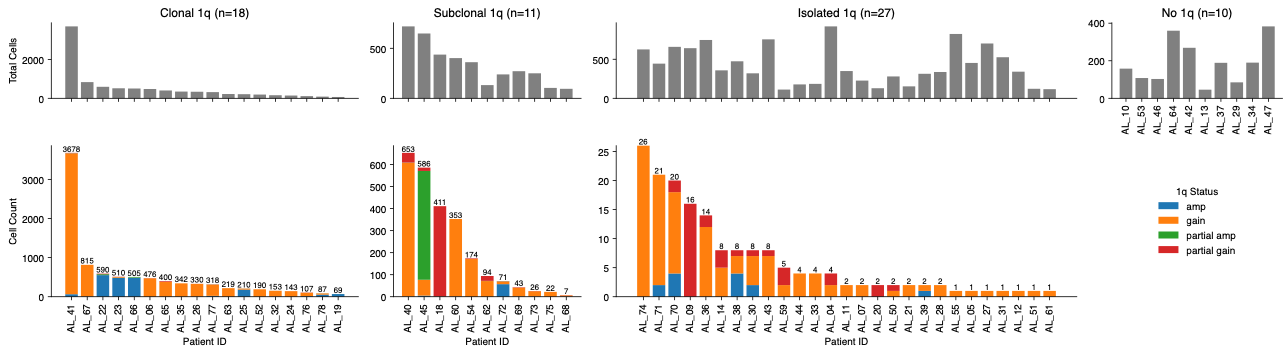

**Supplementary Figure 7: Copy number heterogeneity and 1q gain/13 loss allele states in MAYO_003.** A) Heatmaps of total (left) and allele-specific (right) copy number for all 312 MAYO_003 cells across the three timepoints. Rows are individual cells grouped by clone (right color bar), and columns are genomic positions ordered by chromosome. B) Example copy number profiles showing chromosomes 1 and 13 for 8 cells with distinct combinations of 1q gain and 13 loss allele states from across the three timepoints.

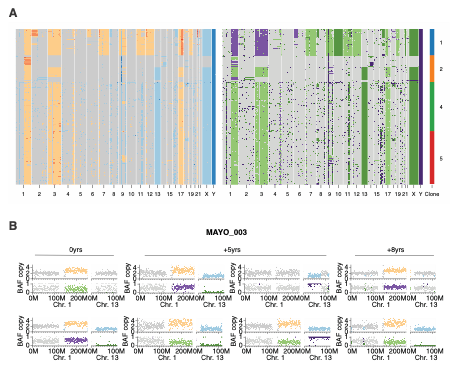

**Supplementary Figure 8: Complex SVs and clustered APOBEC mutagenesis.** Single-stranded DNA exposed during rearrangement is a substrate for APOBEC deaminases, producing clustered mutations near breakpoints. **(A)** Definitions of complex SVs and SNV classes. SNVs were classified as clustered if ≥3 SNVs occurred within 1 kb of each other, and as APOBEC-associated if they were C>T or C>G substitutions at TCW motifs (the peak channels of SBS2 and SBS13). **(B)** Counts of stable and unstable complex SVs, by number of breakpoints in NDMM and RRMM patients. **(C)** Pairwise associations between counts of simple and complex SVs (rows) and counts of SNVs classified as APOBEC, clustered, both or neither (columns) across all NDMM and RRMM patients, after accounting for tumor cell coverage depth. Spearman rho and p-values are shown for each comparison. The strongest correlation was between complex SVs and clustered APOBEC SNVs (rho = 0.82, p = 1.5 × 10⁻⁴). **(D)** Schematic of how SV breakpoints were matched to adjacent SNVs (SNV within 10 kb of an SV breakend; top), and of matching versus mismatching clonality, i.e., whether the SNV and SV were detected in the same set of clones (bottom). **(E)** Proportion of simple and complex SVs with ≥1 adjacent SNV (top) and number of simple and complex SVs per patient (bottom), in patients with ≥1 complex SV. Complex SV breakpoints were more often associated with an adjacent SNV than simple SV breakpoints (paired Wilcoxon signed-rank test, p = 0.016). **(F)** Proportion of SNVs with an adjacent SV, by SNV class (APOBEC, clustered, both or neither; top), and number of SNVs of each class per patient (bottom), in patients with ≥1 complex SV. **(G)** Proportion of adjacent SNV/SV pairs with matching clonality, comparing observed pairs with random pairs (mean ± 95% permutation interval; top), and number of adjacent SNV/SV pairs per patient (bottom), in patients with ≥1 complex SV. Clone specificity was computed from supporting reads. Observed pairs showed higher clonality matching than random pairs in all patients except 80408, which showed minimal SNV-based clonal divergence (aggregate permutation test, 10,000 permutations, p = 1 × 10⁻⁴).

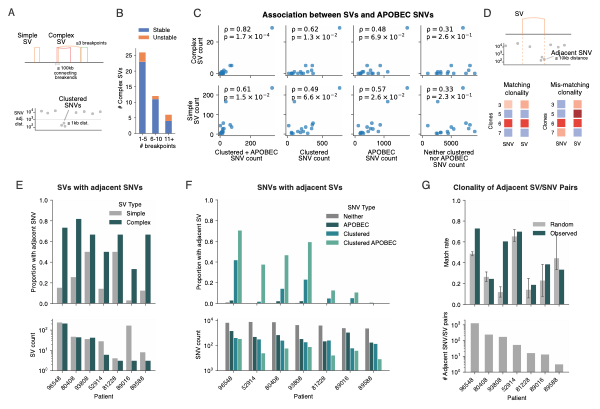

**Supplementary Figure 9: Clone specific compound events.** **A)** Diagram of compound events depicting ancestral compound events from clone specific compound events. Clone specific compound events are those for which the second event is clone specific regardless of when the first event occurred. **B)** Counts of ancestral and clone specific chromosome, arm and segment changes, categorizing each change as compound or non-compound, shown for NDMM and RRMM patients.

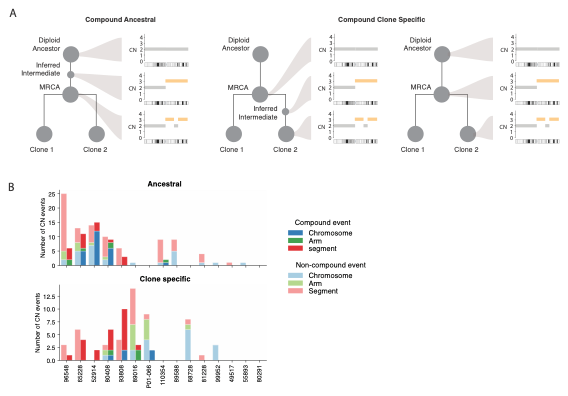
